# RRM-dependent protein interactome of the endosomal RNA transporter Rrm4 defines cargo mRNP regulons

**DOI:** 10.64898/2026.12.15.774197

**Authors:** Kira Müntjes, Nina Kim Stoffel, Markus Tulinski, Johannes Postma, Thomas Lenz, Kai Stühler, Lasse van Wijlick, Michael Feldbrügge

## Abstract

Polar growing cells, such as neurons and hyphae, transport mRNAs along microtubules by endosomal hitchhiking to enable spatiotemporal translation. While recruitment of cargo mRNAs by RNA-binding proteins (RBPs) is well established, how higher-order ribonucleoprotein (mRNP) assemblies orchestrate transport-specific regulons remains elusive. The endosomal mRNA transporter Rrm4 from *Ustilago maydis* contains three N-terminal RNA recognition motifs (RRMs) that recognize distinct sets of cargo mRNAs essential for polar growth. Here, we dissect the RRM-specific protein interactome and identify a defined cohort of partners associated with the functionally important RRMs in both RNA-dependent and RNA-independent manners. Among the latter, the translational repressor Ssd1 is recruited via RRM1, targeting a conserved network of mRNAs that regulate cell wall plasticity and polar growth. We hypothesize that Rrm4 mediates mRNA transport, whereas Ssd1 controls translation during translocation. Our RRM-centric protein profiling reveals a domain-specific interaction platform establishing modular, regulon-specific mRNP networks.

## Introduction

Long-distance transport of mRNAs and their local translation are essential for precise protein expression in space and time. One strategy to achieve subcellular mRNA localization and translation is hitchhiking of mRNAs and ribosomes on the cytoplasmic surface of transport vesicles (Baumann *et al*, 2012; De Pace *et al*, 2024; Higuchi *et al*, 2014). This mechanism is widespread across eukaryotes, ranging from fungi to neurons, and is essential for polar growth (Bauer & Koppers, 2025; Dwivedi *et al*, 2026; Vargas *et al*, 2022; Vazquez-Carrada *et al*, 2026; Zilio *et al*, 2025). mRNA-harbouring transport vesicles are actively transported along microtubules by the action of plus-end directed kinesin and minus-end directed dynein (Baumann *et al*., 2012; Bourke *et al*, 2023; Pohlmann *et al*, 2015)

Central to this translocation process are RNA-binding proteins (RBPs) forming higher-order messenger ribonucleoprotein (mRNP) complexes regulating spatiotemporal translation (Das *et al*, 2021; Hall & Wallace, 2022; Mitchell & Parker, 2014; Niessing *et al*, 2018; Sankaranarayanan *et al*, 2023b). However, the detailed architecture and functional contributions of individual RBPs within mRNP complexes remain poorly understood (Bourke *et al*., 2023). Among the best-studied examples is endosomal hitchhiking of mRNAs during polar growth in infectious hyphae of *U. maydis*. The key RBP Rrm4 attaches to endosomes via three C-terminal MademoiseLLE (MLLE) domains, with the third domain being crucial for binding the main anchoring protein Upa1 (Fig. 1A, Devan *et al*, 2022; Devan *et al*, 2024; Pohlmann *et al*., 2015).

**Fig. 1.**
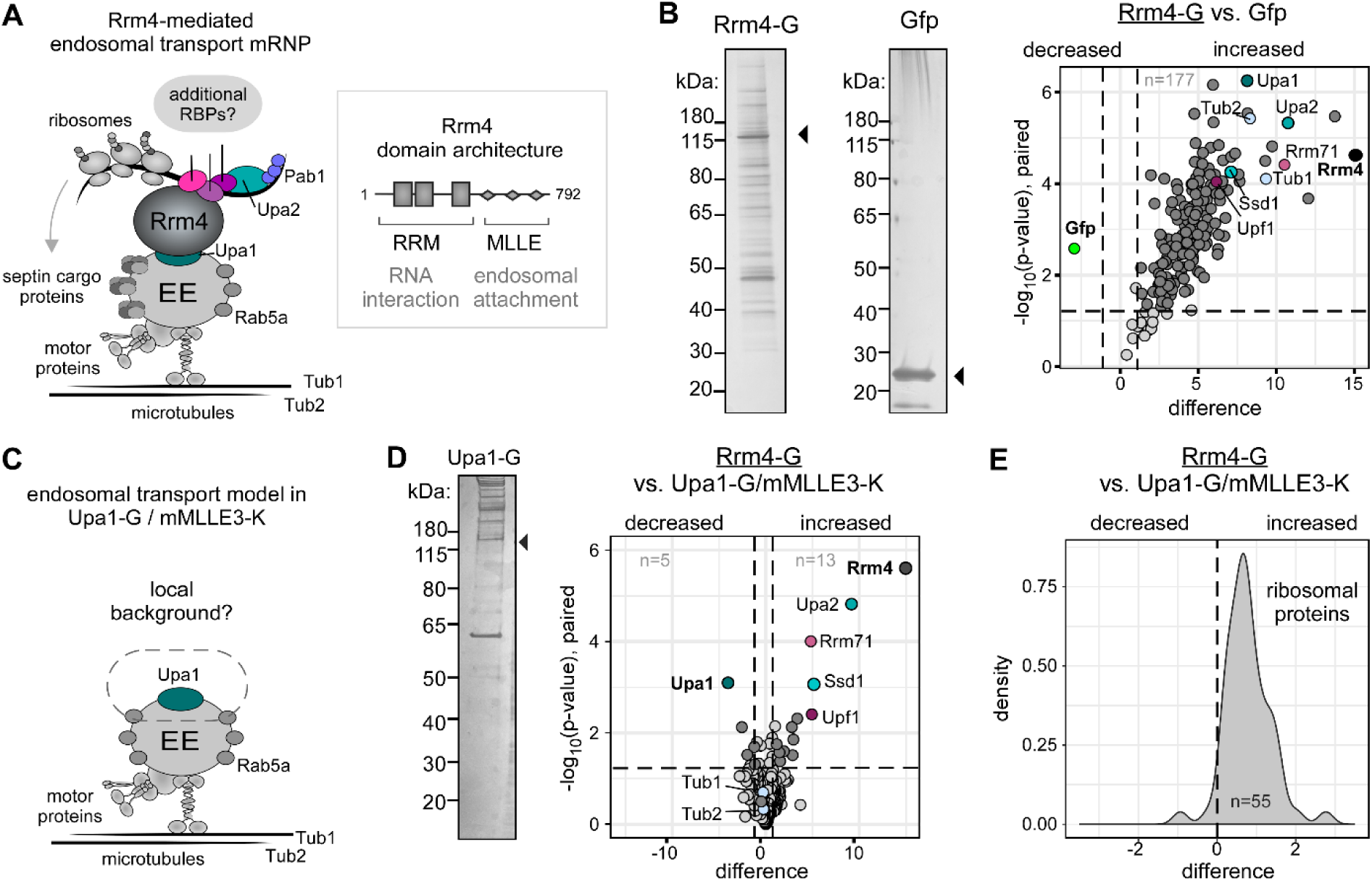
Characterization of the Rrm4-mediated endosomal mRNP complex. (**A**) Schematic model of the translation-active, Rrm4-dependent transport mRNP complex assembled on Rab5a-positive early endosomes (EE). Core components include the endosomal adaptor Upa1 (deep petrol), the mRNP scaffold protein Upa2 (petrol), and the poly(A)-binding protein Pab1 (blue). (Right) Domain architecture of Rrm4, containing three RNA recognition motifs (RRM) for RNA-binding and three MademoiseLLE (MLLE) domains, crucial for endosomal attachment. (**B**) Co-IP of Rrm4-G and free Gfp. Left panels: Silver-stained SDS-PAGE (arrowheads mark Rrm4-G and Gfp at 112 kDa and 28 kDa, respectively). Right panel: Volcano plot comparing Rrm4-G versus Gfp control (five biological replicates). The *difference* represents the change in average log_2_ protein intensities between Rrm4-G and the control Gfp, serving as a measure of protein abundance change. Proteins with significantly increased (difference > 1; -log_10_[p-value] > 1.3) and decreased (difference < −1; –log_10_[p-value] > 1.3) protein abundance are highlighted in dark grey and their quantity is given (i.e., n = 177 increased and n = 1 decreased proteins). (**C**) Schematic representation of the endosomal protein landscape in the mMLLE3 mutant. (**D**) Co-IP of Upa1-G (165 kDa, arrowhead, silver-stained SDS-PAGE). Volcano plot of Rrm4-G versus Upa1-G/mMLLE3-K (five biological replicates, see B for further explanation). (**E**) Density plot of detected ribosomal proteins (n = 55) of Rrm4-G versus Upa1-G/mMLLE3-K.

The RNA-binding capacity of Rrm4 is mediated by three N-terminal RNA recognition motifs (RRMs) that exhibit a strict functional hierarchy: tandem RRM1 and RRM2 are essential for function, whereas RRM3 plays a supporting role in mRNA transport (Fig. 1A, Becht *et al*, 2005; König *et al*, 2009; Olgeiser *et al*, 2019). Our comparative iCLIP2 analysis revealed that the tandem RRMs recognize functionally important binding sites (designated RRM12-BS and RRM123-BS), whereas RRM3 mediates accessory binding roles (Becht *et al*, 2006; Stoffel *et al*, 2026). This process mediates transport of distinct mRNA regulons involved in mitochondrial bioenergetics, septin organization, polarity, and cell wall plasticity - processes essential for hyphal growth (König *et al*., 2009; Olgeiser *et al*., 2019; Postma *et al*, 2026; Stoffel *et al*., 2026). For instance, endosome-coupled translation of septin mRNAs is critical for the assembly of higher-order septin filaments that form a gradient emanating from the cell tip (Baumann *et al*, 2014; Zander *et al*, 2016).

While RNA-protein interactions are central to mRNP assembly, protein-protein interactions are equally crucial for stabilizing and organizing these complexes (Chen & Mayr, 2022; He *et al*, 2023; Lang *et al*, 2021; Licatalosi, 2016). Our previous structure/function-based approach focused on interactions mediated by the C-terminal MLLE domains during endosomal attachment. This revealed distinct protein interactions based on the recognition of short linear motifs in complex partners, which is needed for endosomal attachment (Devan *et al*., 2022; Devan *et al*., 2024). Here, we address another layer of complexity by taking an RRM-centric view on the protein interactome and its impact on mRNA cargos. By generating a high-resolution, proteome-wide map of RRM-specific interactions (Fig. 1A), we asked how RRM-based networking shapes mRNP regulons *in vivo*.

## Results

### A proteome-wide atlas of the Rrm4 interactome

To map the interactome of Rrm4, we used a C-terminally Gfp-tagged version (Rrm4-G) in a strain allowing synchronized hyphal induction, and analyzed mRNP composition six hours post-induction (6 h.p.i.; Fig. 1B; Materials and methods; Baumann *et al*., 2012; Brachmann *et al*, 2001). A strain expressing cytoplasmic Gfp regulated by a constitutively active promoter served as control (Fig. 1B, Olgeiser *et al*., 2019). Comparative anti-Gfp co-immunoprecipitation (co-IP) followed by mass spectrometry (MS)-based label-free quantitative proteomics (LFQ) identified 177 proteins associated with Rrm4-G relative to the Gfp control (Fig. 1B; difference >1; -log_10_[p-value] > 1.3; paired t-test; Supporting information Table S1). These included well-characterized endosomal transport components such as Upa1 and Upa2 (Fig. 1A, Jankowski *et al*, 2019; Pohlmann *et al*., 2015), as well as α- and β-tubulin (Tub1 and Tub2, respectively), consistent with microtubule-based movement (Fig. 1A-B, Baumann *et al*., 2012; Steinberg, 2007). Gene Ontology analysis (GO term, n = 177, Fig. EV1A) further revealed enrichment for ribonucleoprotein complexes and ribosomal proteins, including components of the small and large subunits (34 of 46 known Rps and 22 of 34 known Rpl, respectively), indicating successful co-purification of mRNA-associated cytoplasmic ribosomes (Fig. EV1B). In addition, we identified RBPs such as the fungal-specific RRM-containing protein Rrm71, whose function remains unknown (Fig. EV1C), orthologues of the RNA helicase Upf1 (UP-Frameshift protein 1; Boehm *et al*, 2025; Langer *et al*, 2024, Fig. EV1D) and the translational repressor Ssd1 (Suppressor of SIT4 deletion, Escalante *et al*, 2024; Jansen *et al*, 2009, see below).

To refine the Rrm4 interactome, we analyzed a strain expressing the endosomal adaptor Upa1 C-terminally fused with Gfp (Upa1-G) in a Rrm4 mutant background. The respective Rrm4 version carried a mutation in the third MLLE domain (fused with mKate2; mMLLE3-K), causing detachment of Rrm4 from motile endosomes (Fig. 1A, C) and triggering aberrant hyphal growth (Fig. EV1E-F; Devan *et al*., 2024). Using Upa1-G as a purification handle, we aimed to identify endosomal background proteins (Fig. 1C). Comparing Rrm4-G with Upa1-G/mMLLE3-K identified a specific cohort associated with Rrm4-G, including Upa2, Rrm71, Ssd1, and Upf1 (Fig. 1D). As expected, ribosomal proteins were also enriched with Rrm4-G (Fig. 1E, n = 55), supporting earlier imaging data showing Rrm4-dependent ribosome shuttling (Fig. 1E, EV1G; Higuchi *et al*., 2014; Jankowski *et al*., 2019; Olgeiser *et al*., 2019; Pohlmann *et al*., 2015). In summary, our interactome analysis refines and expands the current model of Rrm4-mediated mRNP composition, revealing a defined cohort of RBPs likely involved in endosomal mRNA transport.

### RRM1 shapes the Rrm4-mRNP profile

To decipher the roles of the individual RRMs (RRM1, RRM2, and RRM3) in shaping mRNP composition, we analyzed three Rrm4-G mutants (mR1-G, mR2-G, and mR3-G) with respective mutations (Fig. 2A-B; Fig. EV2A, Becht *et al*., 2006). Mutations in RRM1 or RRM2 cause loss of function, resulting in bipolarity and reduced cell length, whereas mutation of RRM3 is largely dispensable for polar growth (Fig. EV2B; Becht *et al*., 2006). Importantly, all three mutants retained endosomal hitchhiking, protein stability, and IP efficiency (Fig. EV2C-D; Becht *et al*., 2006; Stoffel *et al*., 2026).

**Fig. 2.**
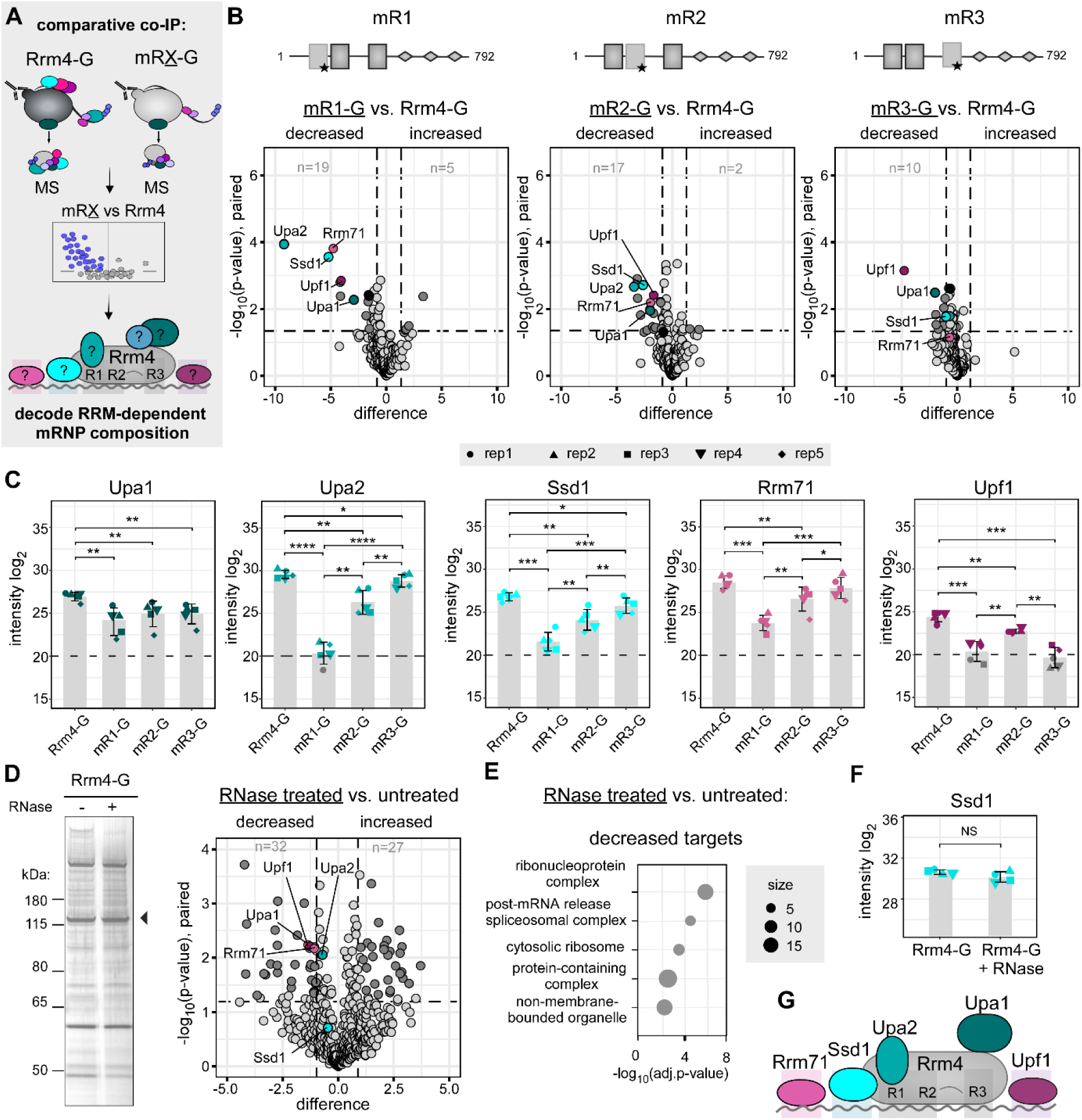
RNA- and RRM-dependent Rrm4-mRNP profile. (**A**) Comparative co-IP MS approach. C-terminal Gfp-tagged RRM mutants (mR1-G, mR2-G, and mR3-G, see B), collectively denoted as mRX-G. (**B**) Volcano plots showing the differential proteomic profiles of Rrm4-G versus the indicated RRM mutants (mR1-G, mR2-G, mR3-G; n = 5 independent biological replicates). Significantly shifting candidate proteins are plotted above the dashed horizontal line (p < 0.05, paired t-test; difference > 1). High-confidence interactors passing a strict Benjamini-Hochberg false discovery rate threshold (FDR-adjusted p < 0.05) are highlighted in Supplementary Table EV1. (**C**) Log_2_ intensity values for selected Rrm4 interactors across Rrm4-G and mutant backgrounds (n = 5 per group; mean ± SD). Asterisks denote adjusted p-values from paired Student’s t-tests comparing each mutant independently against the Rrm4-G reference control, adjusted for multiple testing across the three comparisons per interactor using Holm–Bonferroni correction. Imputed data (originally missing valid intensity values) are shown in grey below the dashed line. (**D**) Co-IP of Rrm4-G with (+) and without RNase treatment (-), visualized by silver-stained SDS-PAGE (left) and corresponding volcano plot (right, four biological replicates, see Fig. 1B for further explanation). (**E**) GO term analysis of significantly decreased interactors upon RNase digestion for the term cellular components (difference < –1; -log_10_[p-value] > 1.3; n = 32). (**F**) Scatter plot of individual replicate differences (Rrm4-G ± RNase) for the target protein Ssd1 (paired Student’s t-test, four biological replicates). Significance levels: * p < 0.05, ** p < 0.01, *** p < 0.001, **** p < 0.0001. (**G**) Schematic summary of the RRM-dependent interaction modes within the Rrm4-mRNP complex. Different interaction modes: Rrm71 and Upf1 interact RNA-dependently (wavy line), whereas Ssd1 and Upa2 interact via RRM1 independently of RNA. Upa1 is known to interact with the C-terminal MLLE domain (Devan *et al*., 2024).

Comparative co-IP MS analysis revealed reduced abundance of co-purifying ribosomal proteins across all three RRM mutants relative to Rrm4-G, reflecting their impaired RNA-binding capacity (Fig. 2D and Fig.EV2B; Becht *et al*., 2006; Stoffel *et al*., 2026). Similarly, association with the RNA surveillance factor Upf1 and the endosomal anchor Upa1 was reduced across all mutants. This underlines that the MLLE-dependent interaction with Upa1 is influenced by RNA-binding of Rrm4 without specific preference of the individual RRMs (Fig. 2B-C; Devan *et al*., 2024; Pohlmann *et al*., 2015). In contrast, Ssd1, Upa2, and Rrm71 exhibited hierarchical dependence on the RRM domains: mutations in RRM3 had only marginal effects, while RRM1 and RRM2 were critical for their association (Fig. 2B-C). These proteomic profiles underscore the distinct contribution of the individual RRMs in shaping Rrm4-mRNP composition.

### Binding partners of Rrm4 interact with RRMs independently of RNA

To further distinguish RNA-dependent from RNA-independent interactions within the Rrm4-mRNP complex, we treated immunoprecipitated Rrm4-G with RNase (Fig. 2D). The efficiency of RNA digestion was validated by *in vivo* UV crosslinking assays (Fig. EV2E; Stoffel *et al*, 2025). After RNase treatment, 32 proteins showed significantly reduced association with Rrm4-G (Fig. 2D; difference < −1; -log_10_[p-value] > 1.3, paired t-test), consistent with recent large-scale studies reporting similar numbers of RNase-sensitive interactions among RBPs (Fradera-Sola *et al*, 2023; Street *et al*, 2024). GO term analysis of the RNase-affected interactome revealed an enrichment for RNA-binding functions (Fig. 2E, n = 32). As expected, the RBPs Rrm71, Upf1, as well as the anchor protein Upa1, exhibited RNase sensitivity (Fig. 2D, Fig. EV2F). In contrast, Upa2 and Ssd1 were markedly less sensitive to RNAse treatment, suggesting predominantly RNA-independent association (Fig. 2F; Fig. EV2G). In summary, our RRM-dependent profile uncovers both RNA-dependent and -independent interaction modes, offering key insights into the architectural principles of endosomal mRNPs.

### RRM1 mediates endosomal co-shuttling of Ssd1 *in vivo*

For in-depth validation, we focused on the translational repressor Ssd1 (Bayne *et al*, 2022; Hu *et al*, 2018; Lee *et al*, 2015; Wanless *et al*, 2014), a novel potential Rrm4 interactor, which shows RRM1-dependent, yet RNA-independent association. Ssd1p, as well as its orthologues GUL-1 and SsdA, are highly conserved across fungi (Fig. 3A, EV3A-B; e.g. *S. cerevisiae, Neurospora crassa, Sordaria macrospora* and *Aspergillus nidulans*; Herold *et al*, 2019; Jansen *et al*., 2009; Modaffari *et al*, 2026; Stein *et al*, 2020). The RBP is characterized by two cold-shock domains (CDS) followed by an RNA-binding domain (RNB) resembling a catalytically inactive RNase domain and a C-terminal DIS3-like exonuclease domain (S1; Fig. 3A; Fig. EV3A-B; Bayne *et al*., 2022; Meze *et al*, 2023). Ssd1p/GUL-1 regulates the translational fate of mRNAs involved in cell wall remodelling (Herold *et al*., 2019; Jansen *et al*., 2009; Kurischko *et al*, 2011; Stein *et al*., 2020) and co-shuttles with endosomes in hyphae, supporting a conserved mechanism (*N. crassa*, *S. macrospora* and *A. nidulans*; Herold *et al*., 2019; Modaffari *et al*., 2026; Stein *et al*., 2020). However, the precise mechanism of recruitment to endosomes and its regulatory role during transit remain unknown.

**Fig. 3.**
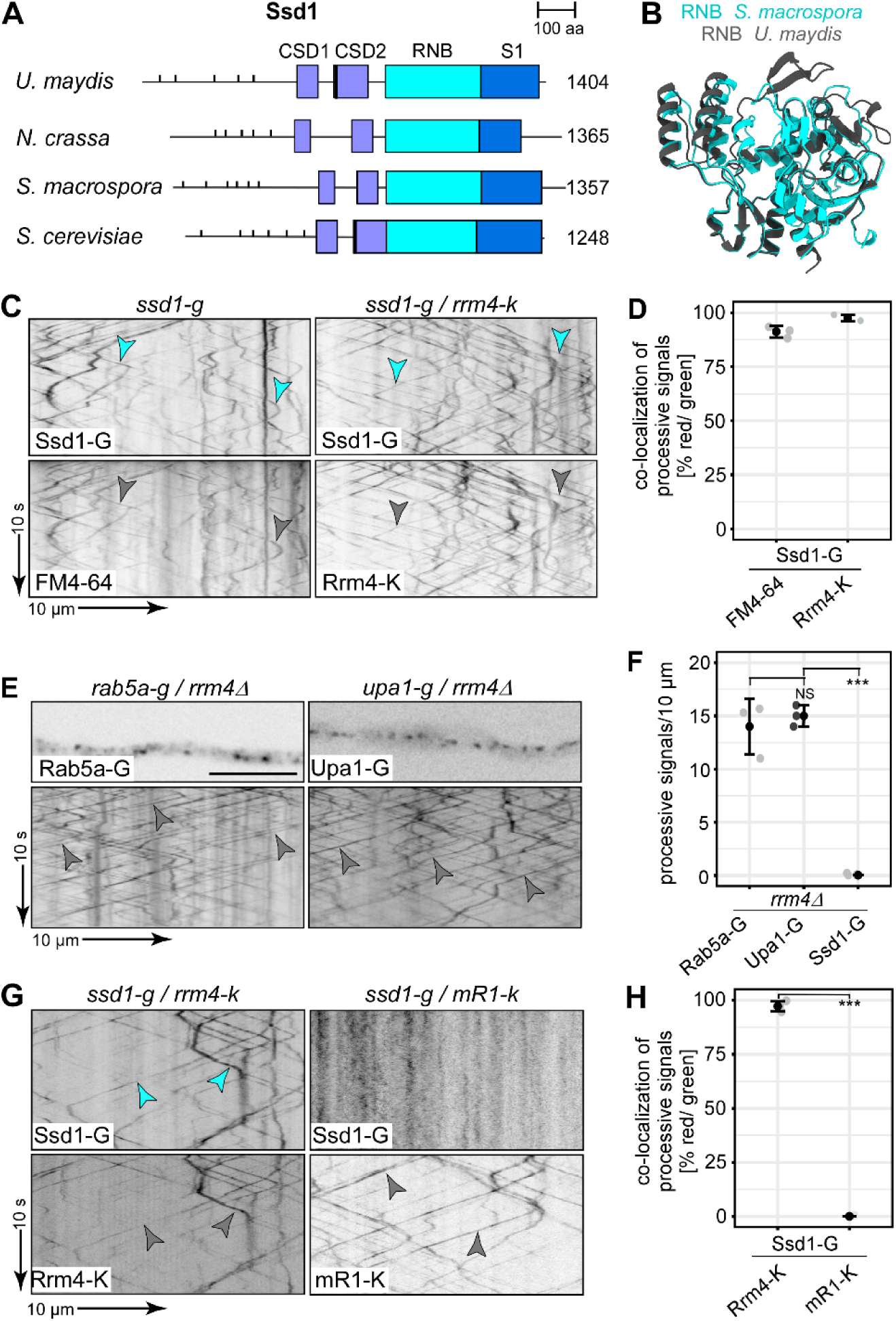
Ssd1 co-localizes with shuttling endosomes RRM1-dependently. (**A**) Predicted domain architecture of Ssd1 in *U. maydis*, *N. crassa*, *S. macrospora*, and *S. cerevisiae*, based on AlphaFold3 predictions (Bayne *et al*., 2022; Abramson *et al*., 2024) highlighting N-terminal phosphorylation sites (black lines; Kurischko *et al*., 2011), cold-shock domains (CSD), an RNA-binding domain (RNB), and a C-terminal DIS3-like exonuclease (S1) domain. (**B**) Structural alignment of the predicted Ssd1 RNB domains from *S. macrospora* and *U. maydis* (AlphaFold3; Abramson *et al*., 2024). (**C**) Inverted kymographs showing Ssd1-G co-localization with endosomes (FM4-64 stain) and with Rrm4-K (mKate2). To record kymographs a region of 30 µm in length was selected, with the hyphal tip located on the right-hand side of each kymograph. Arrowheads indicate co-transport. (**D**) Co-localization events from (C). Data represent mean ± SD from n = 3 independent biological replicates (with N>10; unpaired Student’s t-test). (**E**) Micrographs and corresponding kymographs showing endosomal movement of Rab5a-G (left) and Upa1-G (right) in an *rrm4Δ* background. (**F**) Processive particles shown in (C) and (E). Data represent mean ± SD from n =3 independent biological replicates (with N>10; Statistical significance across the multiple groups was evaluated using a one-way ANOVA followed by Tukey’s post-hoc test (*** p < 0.001; NS, not significant). Ssd1-G/*rrm4 Δ* is shown in Fig. EV3F. (**G**) Kymographs displaying co-localization events of Ssd1-G with Rrm4-K (arrowheads, left panel) and with mR1-K (right panel). (**H**) Quantification of processive co-localization events of Ssd1-G and Rrm4-K or mR1-K shown in (G). Data represent mean ± SD from n = 3 independent biological replicates (N>10; unpaired Student’s t-test). Significance level: *** p < 0.001.

To investigate these aspects in *U. maydis*, we expressed Ssd1 as a C-terminal Gfp fusion protein (Ssd1-G). Live-cell imaging revealed that Ssd1-G undergoes processive bidirectional movement along hyphae and co-localizes with Rrm4-K (C-terminal mKate2 fusion) and FM4-64-labelled endosomes (Fig. 3C-D; Fig. EV3C-E; Vida & Emr, 1995). As expected, Ssd1-G motility was abolished upon treatment with the microtubule inhibitor benomyl (Fig. EV3F; Howard & Aist, 1980).

In the absence of Rrm4 (*rrm4Δ*), Ssd1-G movement was abolished (Fig. EV3F; Devan *et al*., 2024), while the endosomal markers Rab5a-G and Upa1-G remained unaffected, confirming Ssd1 as an endosomal transport mRNP component that is strictly Rrm4-dependent (Fig. 3E-F). Additionally, we observed aberrant Ssd1-G localization in the vicinity of the nucleus, consistent with the perinuclear accumulation of bulk mRNA (Olgeiser *et al*., 2019). Conversely, although loss of Upa1 did not affect shuttling of Rab5a-G, both RBPs, Rrm4-G and Ssd1-G, exhibited aberrant corralled movement (Fig. EV3G-H).

Moreover, our domain-specific interactome analysis (Fig. 2A-C) indicated an RRM1-dependent Rrm4-Ssd1 association. Indeed, Ssd1-G shuttling was abolished in the mutant background, whereas shuttling of mR1-K remained unaffected (Fig. 3G-H). These *in vivo* results strongly support our proteomic data and establish Ssd1 as a *bona fide* interactor on Rrm4-positive endosomes via RRM1. Thus, we discovered a dual role of the RRM1 domain in RNA-binding (Becht *et al*., 2006) and recruitment of RBPs such as the translational regulator Ssd1.

### mRNAs encoding cell wall biosynthesis enzymes contain binding sites for Ssd1 as well as Rrm4

To characterize the molecular function of Ssd1, we analyzed the protein interactome of Ssd1-G in hyphal cells (Fig. 4A, Fig. EV4A; 6 h.p.i.). Comparing Ssd1-G with free Gfp identified 100 enriched candidates, including Rrm71, Tub1, and Tub2, whereas core endosomal transport proteins such as Rrm4, Upa1, and Upa2 were absent (Fig. EV4A, Supplementary Table 1). Hence, Ssd1 and Rrm71 may associate at the periphery of the mRNP complex. Comparing Ssd1-G with Rrm4-G revealed strong enrichment of the large ribosomal subunit in Ssd1-G (Fig. 4A-C, Fig. EV4A-E). Conversely, active translation elongation factors were markedly reduced in Ssd1-G (Fig. 4C; e.g., eEF2). This molecular signature is characteristic of translational repressors and is consistent with the reported function of Ssd1 in other fungal species (Bayne *et al*., 2022; Hu *et al*., 2018; Lee *et al*., 2015; Wanless *et al*., 2014).

**Fig. 4.**
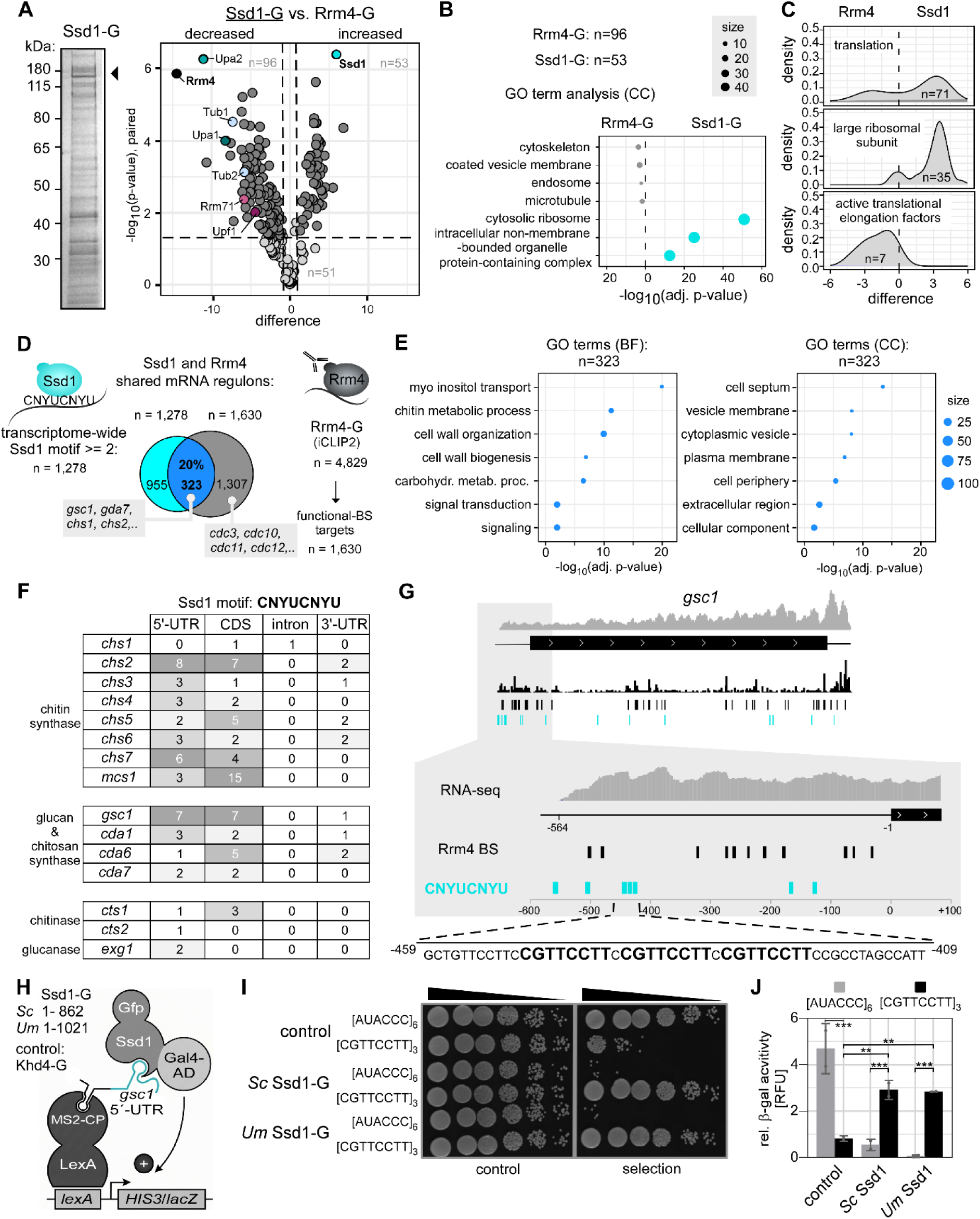
The translational repressor Ssd1 and the RNA transporter Rrm4 share common target mRNAs linking to cell wall plasticity. (**A**) Silver-stained SDS-PAGE of Ssd1-G co-IP (left, arrowhead marks Ssd1-G, 180 kDa). Co-IP MS comparing Ssd1-G versus Rrm4-G (right, five biological replicates, see Fig. 1B for detailed explanation). (**B**) GO term enrichment analysis of the Cellular Component (CC) category for proteins enriched in Ssd1-G (turquoise) or Rrm4-G (grey) (adjusted p-value < 0.05; 110). (**C**) Distribution of protein abundance differences (Ssd1-G vs. Rrm4-G), for translation-associated proteins (top), the large ribosomal subunit (Rpl, middle), and translational elongation factors (bottom). The number of detected proteins per category is indicated. (**D**) Venn diagram showing the intersection between candidate Ssd1 target mRNAs containing at least two Ssd1-binding motifs (CNYUCNYU), identified via a transcriptome-wide search using the RSAT tool (Santana-Garcia *et al*., 2022), and target mRNAs containing functional Rrm4-binding sites (n = 1,630). (**E**) GO term analysis of mRNAs containing both Ssd1 motif (n≥2 with functional binding site Rrm4 binding site, showing enrichment for specific Biological Function (BF) and Cellular Component (CC) categories. (**F**) Analysis of Ssd1 motif distribution of mRNAs encoding cell wall remodeling enzymes. (**G**) Genome browser view of the *gsc1* mRNA encoding 1,3-β-glucan synthase. The tracks display: RNA-seq coverage (grey), Rrm4 iCLIP2 crosslink landscape and predicted binding sites (BS, black), and Ssd1-binding motifs (turquoise, CNYUCNYU). **(H)** Schematic representation of the yeast three-hybrid (Y3H) system used to validate sequence-specific RNA-protein interactions *in vivo*. The RNA bait, containing the target motif (e.g. *gsc1* 5′-UTR), is anchored to the promoter via a LexA-MS2-CP fusion. The prey consists of Ssd1 (*S. cerevisiae* aa 1–862 or *U. maydis* aa 1–1021) fused to Gfp and the Gal4 activation domain (Gal4-AD). Interaction between the RNA bait and prey protein drives the expression of the *HIS3* and *lacZ* reporter genes. **(I)** Y3H growth assay on solid media. Serial dilutions of yeast cells co-expressing the indicated RNA baits (*gsc1*-derived [CGTTCCTT]_3_ or Khd4-specific control [AUACCC]_6_) and Gfp-fusion prey proteins (*Sc* Ssd1, *Um* Ssd1, or control Khd4) were spotted on control (left) and selection plates (right). **(J)** Quantitative Y3H analysis. Bar chart displays the relative β-galactosidase activity (ΔRFU_Gal_ per minute per RFU_Gfp_) for the specified RNA-protein pairs, determined using a fluorogenic substrate. Enzyme activities were normalized to the respective Gfp fluorescence intensities of the prey proteins to account for differences in protein expression (see Fig. EV4H). Data represent mean ± SD from three independent transformant colonies (n = 3). Statistical significance was evaluated using a two-way ANOVA followed by Tukey’s HSD post-hoc test (*** p < 0.001).

To identify Rrm4-Ssd1 co-targeted mRNA regulons, we analyzed published transcriptome-wide RIP-seq data reporting 1,048 GUL-1–associated transcripts in *N*. *crassa* (Data ref: Herold *et al*, 2021), of which 487 have orthologs in *U*. *maydis*. We compared these with our *in vivo* Rrm4 iCLIP2 dataset, which defined 1,630 functionally relevant Rrm4 targets. Of these, 1,017 contain RRM12-binding sites, 888 contain RRM123-binding sites, and many transcripts harbor both classes (Data ref: Stoffel *et al*., 2026). Overlaying both datasets identified a cross-species set of shared targets significantly enriched for plasma membrane and cell periphery-related components, including key cell wall enzymes such as β-1,3-glucan synthase (Gsc1, Fig. EV4F-G). Notably, this initial analysis is correlative and relies on cross-species projections, which represents an inherent limitation.

To further explore a potential common mRNA-binding landscape for Rrm4 and Ssd1, we analysed the transcriptome-wide occurrence of the conserved Ssd1-binding motif CNYUCNYU in 5’ UTR sequences of all annotated *U. maydis* protein-encoding genes (n = 7,049; Bayne *et al*., 2022; Santana-Garcia *et al*, 2022; using the RSAT2022 tool; see Materials and methods). Because the presence of two Ssd1 recognition sites is required for RNA binding *in vitro*, we applied a cut-off of at least two motifs (n = 1,278; Fig. 4D). Comparing these to Rrm4 targets containing functionally important binding sites (containing RRM12-BS and/or RRM123-BS, n = 1,630) identified 323 overlapping transcripts (Fig. 4D). Strikingly, these were enriched for cell periphery, plasma membrane, and polarized growth (Fig. 4E). The associated biological functions included signal transduction as well as cell wall organization and biogenesis (Fig. 4E), in line with the reported role of Ssd1 orthologues as cell wall-related regulator (Dutcher & Gasch, 2024; Escalante *et al*., 2024; Hose *et al*, 2020; Modaffari *et al*., 2026). In contrast, key Rrm4 cargo mRNAs encoding all four septins, which are transported in a translationally active state (Baumann *et al*., 2014; Zander *et al*., 2016), were absent from the overlap, suggesting that Ssd1 preferentially associates with translationally repressed mRNAs.

Furthermore, unbiased mapping of Ssd1-binding motifs (CNYUCNYU) across Rrm4 target mRNAs encoding cell wall enzymes revealed motif enrichment across both their 5′ UTRs and coding sequences (CDS; Fig. 4F), consistent with a potential role in translational regulation (Hinnebusch *et al*, 2016). For example, the *ß*-1,3-glucan synthase *gsc1* mRNA contains multiple Ssd1 motifs distributed within its 5′ UTR and early CDS (Fig. 4F-G). Notably, several Ssd1 motifs cluster in spatial proximity to Rrm4-binding sites (Rrm4-BS) within *gsc1* mRNA (Fig. 4G).

For validation of Ssd1 binding *in vivo*, we performed yeast three-hybrid (Y3H) assays. We compared binding of Ssd1 from *S. cerevisiae* and *U. maydis* (*S*cSsd1 and *Um*Ssd1, respectively) to binding motifs within the *gsc1* 5′-UTR (Fig. 4G, H), containing three consecutive repeats of the predicted CNYUCNYU motif ([CGTTCCTT]_3_). As control we used the well-characterized RBP Khd4 binding motif AUACCC ([AUACCC]_6_; Sankaranarayanan *et al*, 2023a; Vollmeister *et al*, 2009). For verification of protein expression, we used Gfp fusions (Fig. 4H; Fig. EV4H). Both *Sc* Ssd1 and *Um* Ssd1 specifically interact with the *gsc1*-derived [CGTTCCTT]_3_ motif, but fail to interact with the Khd4-specific [AUACCC]_6_ control RNA (Fig. 4I-J). Conversely, the Khd4 control protein interacted exclusively with its cognate [AUACCC]_6_ motif. Thus, *Um* Ssd1 sequence-specifically recognizes the CNYUCNYU motifs present in the *gsc1* transcript and confirms a strictly conserved RNA-binding profile between the Ssd1 orthologues and cognate binding motifs. In essence, based on the observation that Ssd1 binds Rrm4 target mRNAs, we hypothesize that Rrm4-mediated endosomal transport and Ssd1-mediated repression functionally intersect to control the translocation and localized translation of mRNAs critical for cell wall plasticity and polar growth (see below; Bayne *et al*., 2022; Herold *et al*., 2021).

### Rrm4 and Ssd1 regulate cell wall remodeling and integrity in *U. maydis*

To investigate the biological function of Ssd1, we attempted to generate a deletion mutant, but we did not succeed, likely because cell wall regeneration after protoplast formation was impaired (Fig. EV5A). As an alternative, Ssd1-G expression was controlled using the carbon source-regulated promoter *P_crg1_*, which is active in the presence of arabinose (ON) and repressed by glucose (OFF; Fig. 5A-B, Bottin *et al*, 1996).

**Fig. 5.**
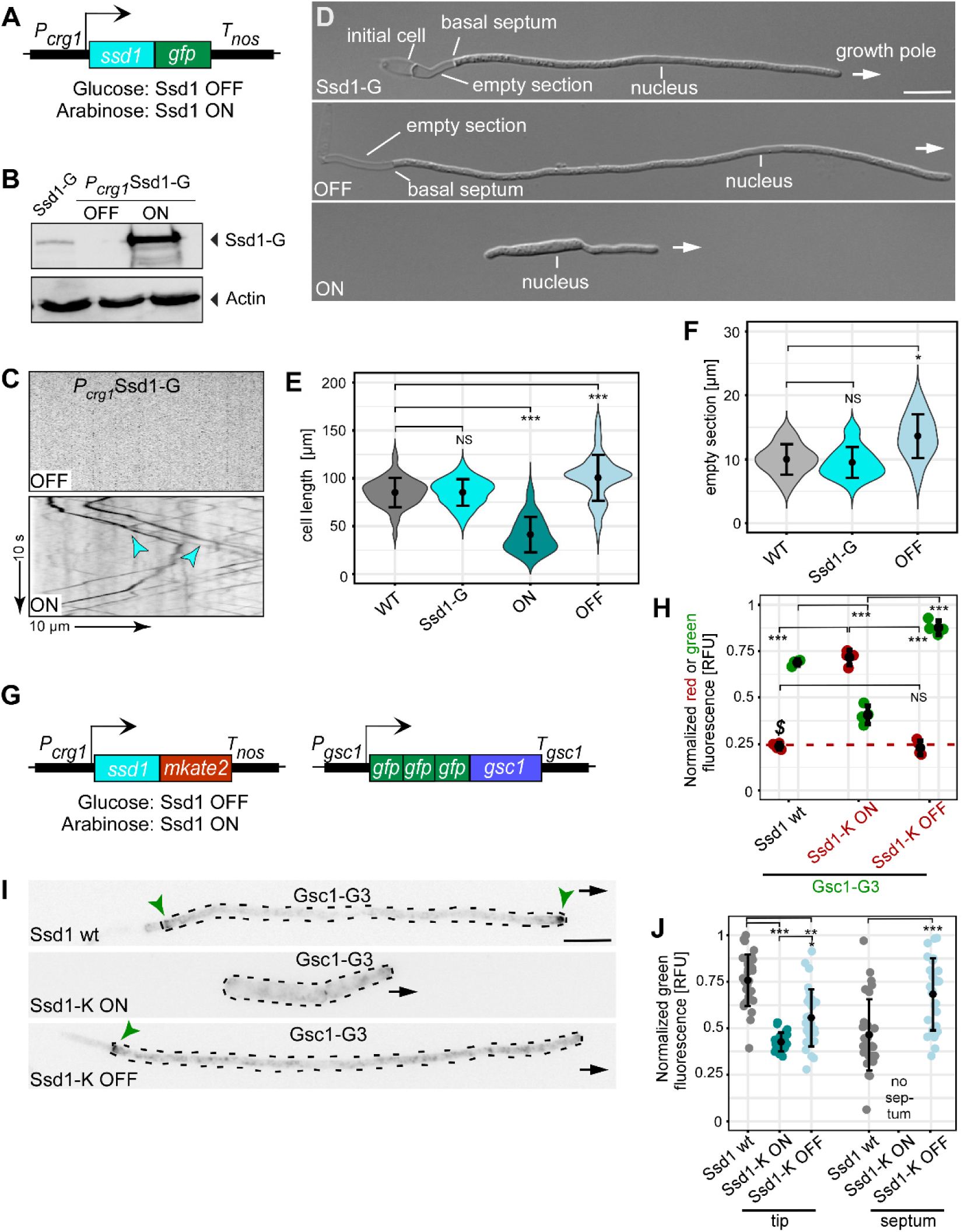
Ssd1 is critical for hyphal growth and apical Gsc1 localization. **(A)** Schematic of the Ssd1-G fusion protein expressed from the glucose-repressible *crg1* promoter. Glucose in the medium prevents expression (OFF), while arabinose induces it (ON). **(B)** Western blot showing that Ssd1-G expression (∼180 kDa, arrowhead) is tightly regulated, appearing only under induced (ON) conditions. Actin serves as a loading control. (**C**) Kymographs of hyphae (6 h.p.i.) illustrate the dynamic bidirectional endosomal movement of Ssd1-G under induced (ON) and repressed (OFF) conditions. To record kymographs a region of 30 µm in length was selected, with the hyphal tip located on the right-hand side of each kymograph. (**D**) Representative micrographs of hyphae (DIC image) from the indicated strains after 6 h.p.i. under repressive (OFF) or inductive (ON) conditions. (**E**) Violin plots quantifying total hyphal length measured from the tip to the basal septum. Internal markers represent the median with interquartile range (IQR) (n > 3, N > 150 hyphae per strain per condition; Statistical significance across the four groups was determined via a non-parametric Kruskal-Wallis test followed by Dunn’s post-hoc correction for multiple comparisons). Internal markers within the violin plots represent the distribution medians with their respective interquartile ranges (IQR). (**F**) Violin plots displaying the length of cytoplasm-free empty sections. Internal markers indicate the median with IQR (n > 3, *N* > 50 hyphae per strain per condition; Statistical significance across the groups was determined via a non-parametric Kruskal-Wallis test followed by Dunn’s post-hoc correction for multiple comparisons). (**G)** Schematic representation of the Gsc1-G3 fusion protein carrying three N-terminal Gfp tags and the Ssd1-K fusion protein expressed under the control of the glucose-repressible *crg1* promoter. Glucose represses Ssd1-K expression (OFF), whereas arabinose induces expression (ON). (**H**) Quantification of eGfp and mKate2 fluorescence intensities normalized to the maximum intensity within the respective fluorescence channel. $ indicates the autofluorescence in the red channel. Data are presented as mean ± SD (n = 4). Statistical significance across the four groups was assessed using one-way ANOVA followed by Tukey’s HSD post-hoc test. (**I)** Representative micrographs showing Gsc1-G3 localization in hyphae from the indicated strains after 6 h.p.i. under repressing (OFF) or inducing (ON) conditions for Ssd1-K and wild-type. Scale bars, 10 µm. (**J)** Quantification of Gsc1-G3 fluorescence intensity within a 5 µm region at the hyphal tip or septal region. Fluorescence intensities were normalized to the maximum intensity within the respective fluorescence channel. Data are presented as mean ± SD (n = 4). Statistical significance across the five groups was assessed using one-way ANOVA followed by Tukey’s HSD post-hoc test. Significance levels: * p < 0.05, ** p < 0.01, *** p < 0.001.

Overexpression of Ssd1-G caused significantly shorter hyphae (Fig. 5D-E, ON). In contrast, loss of Ssd1-G led to elongated hyphae and empty sections (Fig. 5D-F, OFF). This accelerated growth may reflect release of translational repression of mRNAs encoding cell wall enzymes. Consistently, hyphae lacking Ssd1-G showed hypersensitivity to treatment with the translation elongation inhibitor cycloheximide (CHX; Fig. EV5B-C). Although loss of a repressor might be expected to increase translational throughput, chronic derepression often triggers compensatory feedback responses that reduce overall active ribosome capacity, rendering cells sensitized to further pharmacological translation inhibition - a phenomenon similarly observed in *S. cerevisiae* (Dutcher & Gasch, 2024; Hose *et al*., 2020). As a measure of cell wall integrity, we treated hyphae with cell wall-degrading enzymes. Loss of Ssd1 resulted in increased sensitivity, particularly at the growth pole (Fig. EV5D-H), suggesting accelerated but abnormal cell wall formation. Hence, both overexpression and depletion of Ssd1 cause defects in cell wall plasticity.

These results support our model that the translational regulator Ssd1 recognizes binding sites in *gsc1* target mRNAs, thereby regulating expression of Gsc1 to determine local cell wall synthesis. To confirm this hypothesis, we expressed Gsc1 fused at its N-terminus with triple Gfp (Gsc1-G3; Fig. 5G) in a strain with the arabinose regulated strain Ssd1 C-terminally fused with mKate2 (Fig. 5G). Overexpression of Ssd1-K in hyphae 6 h.p.i. resulted in reduced Gsc1-G3 amounts and conversely switching off Ssd1-K expression increased Gsc1-G3 amounts (Fig. 5H). This is consistent with direct translational regulation of Gsc1-G3 via Ssd1.

Studying the subcellular localization revealed that Gsc1-G3 accumulates at sites of active cell wall synthesis, i.e., at the apical growth pole and basal septum (Fig. 5I; Schuster *et al*, 2016). As expected, overexpression of Ssd1-K resulted in no accumulation, since Gsc1 expression is strongly, reduced (Fig. 5I). Although switching off Ssd1-K expression resulted in increased Gsc1 amounts (Fig. 5H), the accumulation of Gsc1-G3 was disturbed specifically at the growth pole but not at the basal septum (Fig. 5I-J). Thus, precise translational regulation of *gsc1* mRNAs is required not only to control Gsc1 protein abundance but also to ensure its proper accumulation at the hyphal growth pole.

Finally, we checked a link to Rrm4 and cell wall synthesis. Our RNA interactome analysis revealed that Rrm4 and Ssd1 share a defined subset of targets, exemplified by *gsc1* mRNA (Fig. 4G-J). To assess the functional relevance of this overlap, we treated hyphae with the Gsc1-specific inhibitor caspofungin (Turner *et al*, 2006) and monitored cell wall integrity by propidium iodide (PI, Brul *et al*, 1997) uptake. As expected, Ssd1-depleted cells showed only mild sensitivity to caspofungin (OFF, Fig. 6A-B), consistent with increased Gsc1 levels upon loss of translational repression. Ssd1 overexpression caused hypersensitivity to caspofungin (ON, Fig. 6A-B), consistent with downregulation of *gsc1* translation and reduced Gsc1 levels (Fig. 5H). Notably, Ssd1-depleted cells also exhibited significantly increased sensitivity to caspofungin compared to wild-type hyphae, though to a lesser extent than upon Ssd1 overexpression (OFF, Fig.6A-B). Although loss of Ssd1 increases overall Gsc1 abundance (Fig. 5H), the enzyme fails to properly accumulate at the apical growth pole (Fig. 5I–J). Because coordinated synthesis of glucans and chitin is essential for cell wall integrity, this spatial mistargeting - together with the baseline cell wall defects observed in our cell wall-degrading enzyme assays (Fig. EV5D–H) - renders Ssd1-depleted hyphae structurally compromised and sensitized to pharmacological Gsc1 inhibition. To probe the role of endosomal mRNA transport in *gsc1* regulation, we analyzed *rrm4* mutants. While wild-type cells and mR3-G were unaffected, the transport-deficient mutants *rrm4Δ*, mR1-G, and mR2-G exhibited marked hypersensitivity (Fig. 6C-D), indicating that spatial mRNA regulation is crucial for cell wall integrity. Taken together, these results suggest that Rrm4 and Ssd1 cooperate to regulate the endosomal translocation of mRNAs encoding cell wall enzymes such as Gsc1, essential for maintaining the defined cellular boundary.

**Fig. 6.**
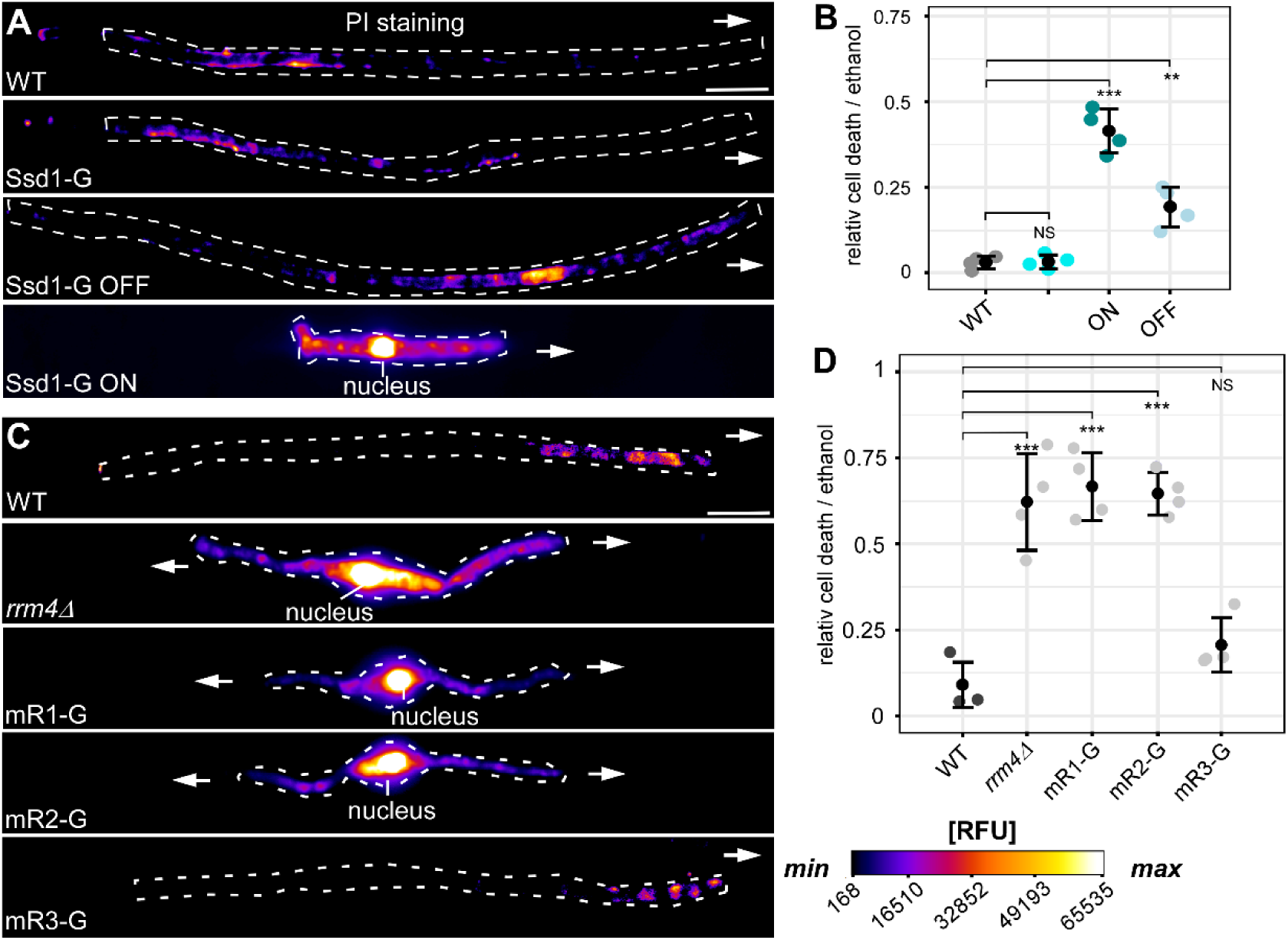
Ssd1 and Rrm4 are critical for hyphal growth and cell wall integrity. (**A**) Increased cell death, indicated by propidium iodide (PI) uptake, visualized with FIRE lookup table, in hyphae with misregulated Ssd1. Cells were treated with 5 µM caspofungin, an inhibitor of β-1,3-glucan synthase, 6 h.p.i. (**B**) Quantification of relative cell death following caspofungin treatment. PI fluorescence intensity was measured using a plate reader and normalized to ethanol-treated controls. Data represent mean ± SD (n = 4). Statistical significance across the four groups was evaluated using a one-way ANOVA followed by Tukey’s HSD post-hoc test. (**C**) PI uptake showing increased cell death in *rrm4Δ* and *mR1-G*, *mR2-G*, and *mR3-G* mutant hyphae following treatment as in (A). Scale bars, 10 µm (**D**) Quantification of relative cell death for the strains shown in (C), performed as described in (B). Data represent mean ± SD (n = 4). Statistical significance across the five groups was determined using a one-way ANOVA followed by Tukey’s HSD post-hoc test. Significance levels: * p < 0.05, ** p < 0.01, *** p < 0.001.

## Discussion

mRNA trafficking is essential for spatiotemporal control of translation during hyphal growth (Vazquez-Carrada *et al*., 2026). Since mRNAs are typically transported within higher-order mRNPs (Khong & Parker, 2020; Pushpalatha & Besse, 2019), their translocation requires the cooperative action of multiple RBPs. How these factors are functionally integrated within transport complexes, however, remains poorly understood across currently studied systems, ranging from fungi to humans (Bourke *et al*., 2023).

### RRM1-dependent mRNP architecture

The RNA recognition motif is the most prevalent RNA-binding domain (Clery *et al*, 2008; Gerstberger *et al*, 2014; Mateos & Staiger, 2023; Schmeing & Hart, 2024). Beyond RNA binding, RRMs can also mediate protein interactions, thereby expanding their role in mRNP assembly (Chen & Mayr, 2022; Corley *et al*, 2020; Dassi, 2017; He *et al*., 2023). This dual functionality increases interaction surfaces and can enhance RNA-binding affinity (Afroz *et al*, 2015; Hennig *et al*, 2014; Korn *et al*, 2021). However, how individual domains within multi-RBD proteins shape the composition, architecture, and functional impact of mRNPs on a proteome-wide scale remains largely unexplored (He *et al*., 2023; Lunde *et al*, 2007).

Our study reveals an RRM-dependent protein-protein and protein-RNA interactome for the long-distance endosomal RNA transporter Rrm4. RBPs such as Rrm71 and Upf1 associate with Rrm4 in an RNA-dependent manner (Fig. 6A). The mRNA surveillance factor Upf1 (Boehm *et al*., 2025) interacts with multiple RBP networks in a RNA-dependent manner in *S. cerevisiae* (Fradera-Sola *et al*., 2023). In contrast, the mRNP scaffold protein Upa2 and the translational repressor Ssd1 are recruited via RRM1 of Rrm4, even in the absence of RNA (Fig. 6A). The interaction of RRM1 with Upa2 most likely co-stabilizes cargo mRNAs (Jankowski *et al*., 2019), whereas recruitment of Ssd1 broadens the regulatory interface of Rrm4 and fine-tunes translational regulation during transit (see below).

Similarly, in *Drosophila melanogaster*, the translational regulator dFMRP binds the quasi-RRM2 domain of Glorund to repress *nanos* mRNA translation (Peng & Gavis, 2022), indicating a common mechanism to recruit translational regulators. Moreover, in humans, the RRM2 domain of the splicing factor U2AF2 mediates both RNA binding and protein interaction with the RBP FUBP1 (Ebersberger *et al*, 2023). In essence, RBDs such as RRM1 of Rrm4 can serve dual roles by binding RNA and recruiting key protein partners (Fig. 6B-C). These multivalent interaction modes shape mRNP composition and enable coordinated regulation of mRNA recognition, translation, and stability during transit (Fig. 7A-C; Chen & Mayr, 2022; He *et al*., 2023; Khong & Parker, 2020).

**Fig. 7.**
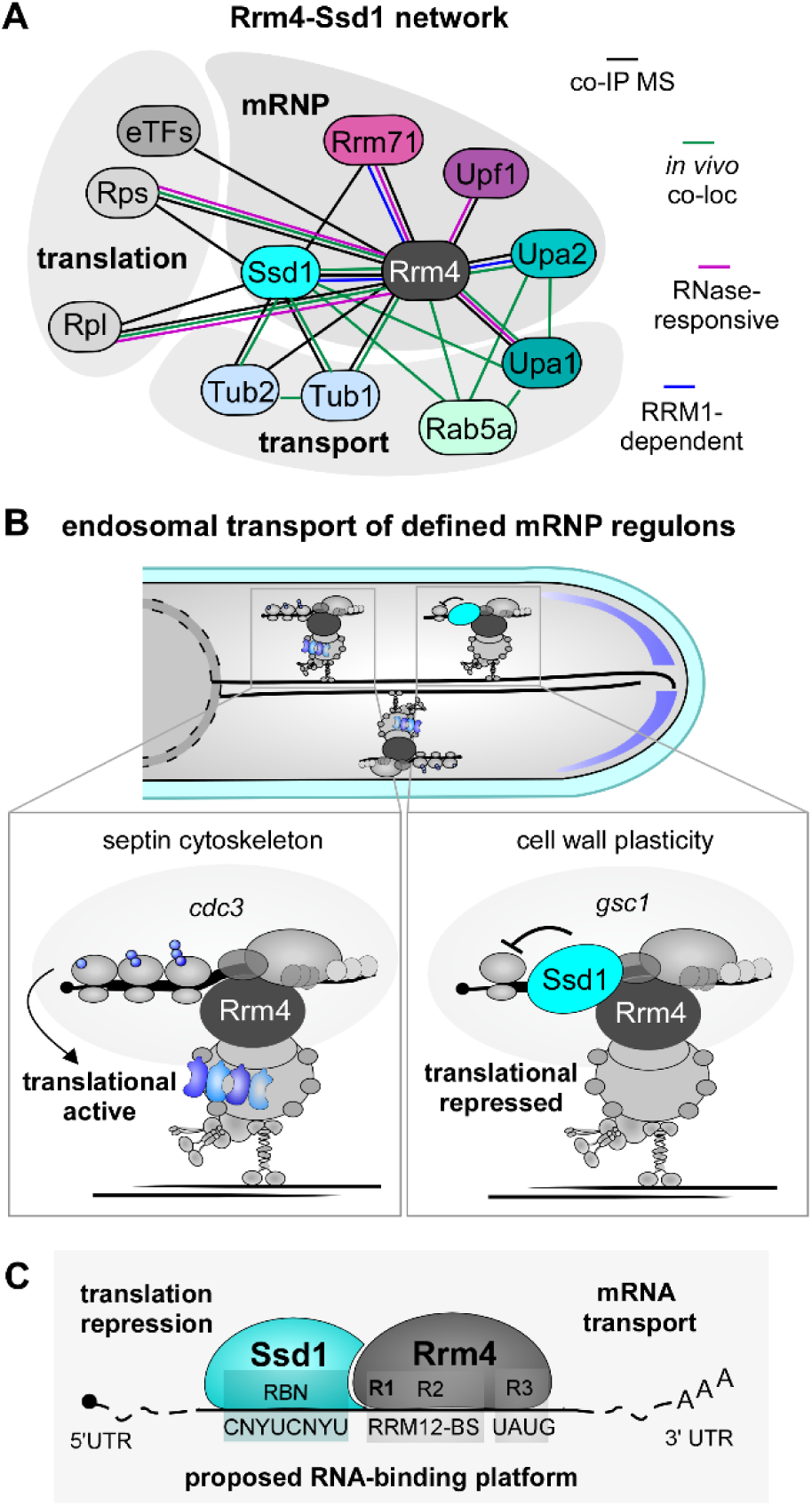
Proposed model of endosomal mRNA hitchhiking and translational regulation mediated by Rrm4-Ssd1 mRNP complexes. **(A)** A comprehensive view of the Rrm4-Ssd1-mediated mRNP network, integrating data from proteomics, live-cell imaging (Fig. 3), and data obtained from previous reports (Becht *et al*., 2006; Devan *et al*., 2024; Jankowski *et al*., 2019; Olgeiser *et al*., 2019; Pohlmann *et al*., 2015). **(B)** Model of regulon-specific mRNA transport on endosomes. While some transcripts, like the septin mRNA *cdc3* are transported in a translationally active state (Baumann *et al*., 2014; Zander *et al*., 2016), cell wall-related targets like *gsc1* are maintained in a translationally repressed state through interplay between RBPs Rrm4 and Ssd1. (**C**) The RRM1-dependent interaction between Rrm4-Ssd1 and their hypothetical cooperative RNA-binding landscape is essential for transcript selection and regulation of translocation.

### The RNA transporter Rrm4 recruits the translational repressor Ssd1 for regulon-specific transport

The conserved RBP Ssd1 is involved in regulating cell cycle, stress responses, polar growth, cell wall remodeling, and virulence across diverse fungal systems, including the model yeasts *S. cerevisiae* and *Schizosaccharomyces pombe* (Gank *et al*, 2008; Hu *et al*., 2018; Jansen *et al*., 2009; Kurischko *et al*., 2011; Miles *et al*, 2019; Tanaka *et al*, 2007; Thammahong *et al*, 2019) as well as human and plant pathogens such as *Candida albicans*, *Candida glabrata*, *Aspergillus fumigatus*, and *Magnaporthe oryzae* (Gank *et al*, 2008; Hu *et al*., 2018; Miles *et al*, 2019; Thammahong *et al*, 2019). At the molecular level, it binds within 5′ UTRs of target mRNAs, involved in cell wall homeostasis, and inhibits their translation (Bayne *et al*., 2022; Hu *et al*., 2018; Lee *et al*., 2015; Wanless *et al*., 2014). Ssd1 shuttling on endosomes has been observed in *N. crassa* and *S. macrospora* (Herold *et al*., 2021; Stein *et al*., 2020), although its exact anchoring mechanism, mRNA cargo, and regulatory function during transit remain unresolved. Recently, it was discovered that SsdA, the Ssd1 orthologue in *A. nidulans*, hitchhikes on early endosomes depending on the adaptor proteins PxdA and DipA, which are also important for endosomal hitchhiking of peroxisomes (Salogiannis *et al*, 2021; Salogiannis *et al*, 2016). Currently, the key RNA transporter protein is not known, but based on our results an RRM protein might be a good candidate (Modaffari *et al*., 2026).

Here, our results uncover RRM1-dependent recruitment and support a model in which Rrm4 and Ssd1 act in concert during mRNA translocation (Fig. 6A-B), a process critical for cell wall plasticity. This interpretation is supported by three observations: (i) Ssd1-binding motifs and Rrm4-BS are co-enriched in mRNAs encoding cell wall-modifying enzymes such as Gsc1; note that the initial regulon overlap is correlative and relies on cross-species projections, which constitutes an inherent limitation; (ii) Ssd1 associates with proteins of the large ribosomal subunit, and loss of Ssd1 causes hypersensitivity to translation inhibition; and (iii) Ssd1 misregulation disrupts cell wall integrity. Importantly, our Y3H analysis validates this target landscape *in vivo*, demonstrating that Ssd1 from *U. maydis* as well as *S. cerevisiae* recognizes the 5’ UTR of *gsc1* mRNA containing three CNYUCNYU binding motifs. This is consistent with results from other systems showing evolutionary conservation of Ssd1/CNYUCNYU interaction (Herold *et al*., 2019; Jansen *et al*., 2009; Modaffari *et al*., 2026).

According to our model, Ssd1 overexpression represses translation of *gsc1* mRNA, while loss of Rrm4 impairs mRNA delivery, both causing similar defects (Fig. 7B-C). This illustrates their cooperative target selection but distinct roles in regulating mRNA fate, establishing Rrm4-Ssd1 as a dedicated transport regulon essential for spatiotemporal *de novo* expression of cell wall synthetic enzymes (Fig. 7B-C).

In this context, it is noteworthy that in *Trichoderma reesei*, vesicle-based recycling of glucan synthases occurs in subapical regions, highlighting the interplay between vesicle transport during localized translation (Rrm4-Ssd1 mediated) and recycling (Schuster *et al*, 2025). The division of labor between RNA transport and translational regulation resembles *ASH1* mRNA transport mediated by She2p/She3p in *S. cerevisiae* and ZBP1-associated *ACTB* transport in neurons (Böhl *et al*, 2000; Das *et al*., 2021; Lee *et al*, 2022; Niessing *et al*., 2018). In both cases, transcripts are transported in a translationally repressed state and activated only upon arrival at their destination (Dalla Costa *et al*, 2021; Paquin & Chartrand, 2008; Paquin *et al*, 2007).

In other systems, translational repression is relieved by altering the phosphorylation status of the inhibitor (Deng *et al*, 2008; Hüttelmaier *et al*, 2005; Pushpalatha & Besse, 2019). Similarly, Ssd1p activity in *S. cerevisiae* is regulated by N-terminal Cbk1p-dependent phosphorylation (Herold & Yarden, 2017; Kurischko *et al*., 2011; Nunez *et al*, 2016), most likely at the growth pole (Kurischko *et al*., 2011). Supporting this, recent findings in *A. nidulans* demonstrate that SsdA phosphorylation sites of the Cbk1p homologous kinase CotA are crucial to regulate the disassembly of larger SsdA-containing mRNPs at the hyphal tip (Modaffari *et al*., 2026). A comparable mechanism may operate in hyphae of *U. maydis*, consistent with the observation that loss of the Cbk1 homolog Ukc1 causes morphological defects (Dürrenberger & Kronstad, 1999; Sartorel & Perez-Martin, 2012).

Endosomes are traditionally viewed as translationally active platforms functioning across eukaryotes, from fungi and vertebrates to mammals (Baumann *et al*., 2014; Cioni *et al*, 2019; Higuchi *et al*., 2014; Popovic *et al*, 2020). However, our data refine this view by showing how translational regulon specificity could be defined through cooperation between Rrm4 and Ssd1 (Fig. 6B-C). Notably, similar regulon-specific principles have recently been uncovered in neurons using integrative multi-omics approaches (Jung *et al*, 2023). Thus, our work underscores the biological significance of RBP networking (Fig. 6A) and also reveals an additional layer of complexity in the spatiotemporal regulation of endosomal mRNA translocation in space and time (Fig. 6B-C).

### Conclusion

Our RRM-dependent large-scale study provides a framework for dissecting multi-RBD protein interaction networks *in vivo*. Beyond the established co-translational transport of septin mRNAs for heteromeric complex assembly (Baumann *et al*., 2014), we identified a translationally repressed mRNA regulon that determines cell wall plasticity. This regulon is coordinated by the action of two RBPs, Rrm4 and Ssd1, with distinct yet complementary functions. Moreover, we hypothesize a recruitment architecture in which multiple RBDs reinforce an intricate RNA-protein network: RRM1 emerges as a central hub that recognizes functionally important RNA-binding sites (Stoffel *et al*., 2026) and recruits the RBP Ssd1, conceptually linking RNA recognition to translational regulation during transit. We propose that these fundamental principles are applicable also for other multi-RRM proteins, such as members of the human HuC/HuD/HuR family (Human antigen C/D/R; Bronicki & Jasmin, 2013; Mulligan & Bicknell, 2023; Tebaldi *et al*, 2018). Thus, our findings advance the understanding of mRNA transport and localized translation and may also have broader implications, ranging from antifungal strategies in fighting pathogens to potential therapeutic avenues in neurological disorders and cancer (Bertoldo *et al*, 2023; Gebauer *et al*, 2021; Jungfleisch & Gebauer, 2025; Schmeing & Hart, 2024).

## Materials and methods

### Plasmids, strains, and growth conditions

The laboratory strain AB33 of *Ustilago maydis* served as the background strain (Brachmann *et al*., 2001), chosen for its ability to synchronize filamentous growth by altering the nitrogen source. Pre- and main cultures were cultivated in complete medium (CM) containing 1% (w/v) glucose at 28°C with constant shaking at 200 rpm until an optical density at 600 nm (OD_600_) of 0.5 was reached. To induce filamentous growth, cells were transferred to nitrate minimal medium (NM) supplemented with 1% (w/v) glucose and incubated at 28°C with constant shaking at 200 rpm for 6 hours post-induction (h.p.i.; Brachmann *et al*., 2001). For experiments requiring *crg*-promoter regulation (Bottin *et al*., 1996), cells were grown in 1% (w/v) arabinose for activation and in 1% (w/v) glucose for repression. All *U. maydis* strains used for co-immunoprecipitation (co-IP) and cell biology experiments are detailed in Supporting Information Table S3; the corresponding plasmids for strain generation are listed in Supporting Information Table S4. For yeast three-hybrid (Y3H) assays, *Saccharomyces cerevisiae* strains were cultivated at 30°C in synthetic complete (SC) drop-out medium lacking specific amino acids (uracil, leucine, and/or histidine) to maintain plasmid selection. The specific *S. cerevisiae* strains and plasmids (König *et al*, 2007; SenGupta *et al*, 1996) used in this study are detailed in Supporting Information Tables S5 and S6.

### Microscopy

Laser-based epifluorescence microscopy was conducted using a Zeiss Axio Observer.Z1, following a previous report (Zander *et al*., 2016). As previously described, cells were grown in 20 mL cultures to an OD_600_ of 0.5, followed by induction of filamentous growth for 6 h.p.i. To quantify the number of shuttling particles (Gfp, mKate2, Rfp, mCherry), movies were recorded with an exposure time of 150 ms for a total of 150 frames (Zander *et al*., 2016). Kymographs were generated within a 30 µm section of the hyphal cells starting from the cell tip. Only processive particles that traveled more than 5 µm were counted as moving particles. Each experiment involved at least three biological replicates (n≥3) and a minimum of >10 cells per experiment (N≥10). 50 µM benomyl treatment (Sigma-Aldrich) and 0.8 µM FM4-64 (Invitrogen) staining were performed as described (Baumann *et al*., 2012; Becht *et al*., 2006). For processing and analysis of movies, kymographs, and images, the Metamorph software (Version 7.7.0.0, Molecular Devices, Seattle, IL, USA) was used. To improve the visualization of PI accumulation, the Fire LUT (lookup table ‘Fire’) was applied, which maps low fluorescence intensities to black and high intensities progressively to red, yellow, and white. For cell segmentation and marking of PI-positive cells, thresholding and segmentation tools within Fiji (2.14.0) were used. For the quantification of Gsc1-G3 fluorescence signals at hyphal tips and septa, fluorescence intensity measurements were performed using defined regions of interest (ROIs) of 5 × 5 µm. The fluorescence intensity within each ROI was measured separately at the hyphal tip and septum. Fluorescence intensities were normalized to the maximum signal intensity across all measurements. Thresholding and segmentation were performed using Fiji (version 2.14.0). Final image layouts and annotations were adjusted using Inkscape (1.4). Statistical analyses were performed in RStudio (version R 4.4.2). Gfp and Ssd1-Kat fluorescence signals in Gsc1-G3 cultures were quantified using four technical replicates from four independent biological replicates. eGfp and mKate2 fluorescence signals were analyzed separately and normalized to the maximum intensity of their respective fluorescence channels across the entire dataset. This normalization allowed comparison of relative fluorescence signal intensities between samples. Fluorescence signals of eGfp and mKate2 were quantified using a Tecan microplate reader (Tecan Infinite i200). Gfp fluorescence was measured at an excitation wavelength of 485 nm and an emission wavelength of 535 nm, using bandwidths of 20 nm and 25 nm, respectively. mKate2 fluorescence was measured at an excitation wavelength of 580 nm and an emission wavelength of 610 nm, using bandwidths of 20 nm for both excitation and emission.

### Beta-glucanase and glucan synthase inhibitor treatment

Sporidial cells with an OD_600_ of 0.5 were grown in NM for hyphal induction and incubated for 6 h. After this time, 10 µL of the hyphal suspension was added to a well of an 8-well Uncoated µ-Slide (Ibidi, Cat.No:80801) containing 200 µL of NM. To induce cell wall stress, VinoTaste® Pro (CAS no. 9074-98-0) was applied at a final concentration of 60 µg/mL, and caspofungin at 5 µM (Micafungin Merck KGaA, CAS no. 208538-73-2). 5 nM Propidium Iodide (Merck KGaA, 25535-16-4) was used as a DNA stain and cell wall permeability marker. The samples were gently shaken on a Speci mix (Sybron Thermolyne 92641) and incubated for 20 min at room temperature. Finally, cells were analyzed microscopically and quantified by Tecan Plate Reader (Tecan Infinite i200). For the quantification of PI an excitation wavelength of 532 nm and an emission wavelength of 630 nm were used.

### Co-immunoprecipitation

For comparative co-IP experiments, *U. maydis* cultures (100 mL, OD₆₀₀ = 0.5) were grown under filament-inducing conditions for 6 h.p.i. Cell harvesting and cryogenic disruption were performed as described in the microbial iCLIP2 protocol (Stoffel *et al*., 2025). Briefly, hyphae were harvested by centrifugation (7,150 × g, 10 min, 4°C), washed with 10 mL ice-cold PBS (phosphate-buffered saline), and resuspended in 4 mL PBS. The suspension was divided into four 2 mL reaction tubes (∼25 mL culture equivalents per tube) and centrifuged (16,200 × g, 5 min, 4°C). After complete removal of the supernatant, tubes were flash-frozen in liquid nitrogen and stored at −70°C. For cell disruption, a single 5 mm steel bead was added to each tube, which was placed in a pre-cooled TissueLyser adapter (Qiagen). Samples were disrupted twice for 30 s at 30 Hz (Retsch MM400), with a liquid nitrogen cooling step in between. The resulting cryopowder was resuspended in 800 µL co-IP lysis buffer (50 mM Tris-HCl, pH 7.4; 100 mM NaCl; 0.5% IGEPAL CA-630; 0.5 mM EGTA, pH 8.0). Immediately before use, inhibitors were freshly added to 2 mL lysis buffer: 2× Complete Protease Inhibitor (EDTA-free; Merck, 11873580001), 1 mM DTT, 1 mM PMSF, 2 µL SUPERase-In (Thermo Fisher, AM2696), and 100 µg/mL cycloheximide. The homogenate was clarified by centrifugation (16,200 × g, 10 min, 4°C), and the supernatant was transferred to a new pre-chilled tube and centrifuged again (16,200 × g, 5 min, 4°C). Clear lysates were pooled into a pre-cooled 50 mL tube. Protein concentrations were determined using the BCA assay (Thermo Fisher, Pierce™ 23225) and normalized to the lowest concentration (target: ∼2 mg/mL). For each sample, 2 mL of normalized lysate was incubated with 30 µL pre-washed GFP-Trap beads (Chromotek, gtma-20) in a pre-chilled 2 mL tube. Beads were pre-washed twice in lysis buffer (without inhibitors) using a magnetic rack. Immunoprecipitation was performed at 4°C for 1 h with constant rotation. Beads were washed twice in lysis buffer (without inhibitors), transferred to a new pre-cooled 1.5 mL tube, and washed once more. Beads were resuspended in 1 mL lysis buffer and stored on ice at 4°C. For SDS-PAGE, 150 µL (∼15%) of beads were transferred to a fresh tube, supernatant was removed, and beads were resuspended in 20 µL 1× NuPAGE LDS sample buffer with DTT (Thermo Fisher, NP0007). Samples were denatured by boiling and loaded onto a 4–12% NuPAGE™ Bis-Tris gel (Thermo Fisher, NP0321), followed by electrophoresis at 180 V for 1.5 h. Protein bands were visualized by silver staining (Pierce™ Silver Stain Kit, 24612) per the manufacturer’s protocol. The remaining 850 µL bead suspension was stored at 4°C for further analysis.

### Optional RNase treatment

For a comparative co-IP under RNase-treated and untreated conditions, 200 mL OD_600_ = 0.5 cultures were grown, and filamentous growth was induced as described before. The co-IP buffer (described above) was prepared without RNase inhibitor to prevent interference with subsequent RNase digestion. To preserve RNA integrity in the untreated samples, all handling steps were performed at 4°C and completed as quickly as possible. After immunoprecipitation and washing, the bead solution was split into two test tubes and magnetically separated. Afterwards, the beads of one of the test tubes (RNase-treated sample) were resuspended in 50 µL of 1× PNK buffer (20 mM Tris–HCl, pH 7.4, 10 mM MgCl_2_, 0.2% Tween-20) with 10 µL RNase I (Life Technologies, AM2295) and 10 µL RNase A (10 mg/mL, Boehringer Ingelheim). Control samples (untreated) were processed identically, except that no RNase was added, ensuring comparability between conditions. The beads were incubated at 37°C for 10 min in a thermomixer at 1,000 rpm, washed twice with 1 mL of lysis buffer. Subsequent steps followed the standard co-IP procedure as described before.

### Mass spectrometry and data analysis

Comparative co-IP MS analyses were performed in two separate batches:

<u>Batch I:</u> five replicates each: Rrm4-G, mR1-G, mR2-G, mR3-G, Gfp, Upa1-G, and Ssd1-G.

<u>Batch II:</u> four replicates each: Rrm4-G and Rrm4-G with RNase treatment.

For sample preparation, the beads were magnetically collected, and the supernatant was removed. Beads were washed four times with 200 µL 80% ethanol, followed by a single wash step using 200 µL HPLC-grade acetonitrile. On-bead digestion of proteins was performed by keeping the beads suspended by rotation in 20 µL of 50 mM triethylammonium bicarbonate (TEAB) containing 0.1 µg trypsin (Serva, Heidelberg, Germany, #37286.04) for >20 h at 37°C and, after the addition of an additional 2 µL of 50 mM TEAB containing 0.1 µg trypsin, for further >2.5 h at 37°C. The beads were magnetically retained, and the supernatant containing the peptides was transferred to new tubes. LC-MS analyses were performed using 5% of the respective peptide solutions added to 16 µL of 0.1% trifluoroacetic acid for injection into the LC-MS system. LC-MS analysis: nanoLC-MS/MS in data-dependent acquisition (DDA) mode was used for label-free peptide/protein identification and quantification: Peptides were separated on a Rapid Separation Liquid Chromatography System (Ultimate 3000, Thermo Fisher) by, first, concentrating the peptides on a trap column (Acclaim PepMap100, 3 µm C18 particle size, 100 Å pore size, 75 µm inner diameter, 2 cm length, Thermo Fisher Scientific, Dreieich, Germany) using a flow rate of 6 µL/min for 10 min with 0.1% TFA as mobile phase. Actual peptide separation was performed on the analytical column (Acclaim PepMapRSLC, 2 µm C18 particle size, 100 Å pore size, 75 µm inner diameter, 25 cm length, Thermo Fisher Scientific, Dreieich, Germany) heated to 60°C using a flow rate of 300 nL/min and a 1 h gradient from 4 to 40% solvent B (solvent A: 0.1% (v/v) formic acid in water; solvent B: 0.1% (v/v) formic acid, 84% (v/v) ACN in water). Eluted peptides were processed via a nano-source electron spray ionization (ESI) interface equipped with distally coated SilicaTip emitters (New Objective, Woburn, MA, USA) into the online-coupled Q Exactive plus hybrid quadrupole Orbitrap mass spectrometer (Thermo Fisher Scientific, Dreieich, Germany; Software: XCalibur 4.1, SII 1.4, Tune 2.9) operated in positive mode with a spray voltage of 1.5 kV and the capillary temperature set to 250°C. Precursor mass spectra were recorded in the Orbitrap analyser within a scan range of 200–2000 m/z and a resolution of 140,000 (maximum injection time 50 ms, automatic gain control target value 3,000,000, profile mode). A maximum of 20 precursors with charge states +2 and +3 were isolated with a 4 m/z isolation window and were fragmented via higher energy collision-induced dissociation with a normalized collision energy of 30%. Precursors that were chosen for fragmentation were dynamically excluded from further isolation for the next 10 s. MS2 spectra were recorded in a scan range of 200–2000 m/z with a resolution of 17,500 in centroid mode with a maximal injection time of 50 ms and a target value for the automatic gain control set to 100,000.

MaxQuant (version 2.5.0.0) was used for peptide/protein identification and quantification, employing the *U. maydis* sequence database at UniProt (UniProtKB, downloaded on 30/08/2023, 6805 entries) completed with mutant-specific sequences (fusion proteins were represented by separate sequences for the fused proteins) using tryptic cleavage specificity (behind K and R) and a maximum of two missed cleavage sites. Methionine oxidation and N-terminal acetylation were considered as variable modifications. Match between runs was applied. A false discovery rate of 1% at the protein and peptide levels was set as an identification threshold using the reversed decoy database approach. Statistical analysis was performed based on experiment-pairwise median log_2_ (fold change) normalized (separately for the replicates of each experimental group) MaxQuant log_2_-transformed protein intensities using the “R” (v4.4.0) programming language after removing potential contaminants, reverse hits, proteins only identified by modified peptides, and proteins without valid intensity values (batch I: 327 proteins with Rrm4 wild-type and mutants combined to one Rrm4 entry and batch II: 784 proteins). Principal component analysis (PCA) was performed using the *prcomp* function, and cluster analysis using the *heatmap* function with *ward.D2* as the hclust method on proteins with a complete set of valid values over all samples. Based on these quality controls, the first replicates of Rrm4-G treated with and without RNase of batch II were identified as outliers and excluded from further statistical analysis. Missing values were filled in (imputed) with random values from a downshifted normal distribution (0.3 s.d. width, 1.8 s.d. downshift) derived from all valid normalized log_2_ values over all samples. Statistical comparison between two experimental groups (e.g., Upa1-G vs. Rrm4-G with five replicates each), was performed by the difference of means (difference, x-axis of volcano plots) and the negative decadic logarithm of Student’s t-test (paired, homoscedastic) p-values (-log_10_[p-value], y-axis of volcano plots) of the log_2_ intensities for each protein that contained a minimum of four valid (not imputed) values for the replicates in at least one of the two experimental groups. For label-free quantification (LFQ) processing, a filtering threshold of a difference > 1 and an uncorrected *p*-value < 0.05 was chosen. This permissive exploratory window was intentionally selected to maximize candidate target discovery, with the prerequisite that critical interaction candidates undergo direct, independent downstream biological validation. To provide additional stringency, a dedicated column was included in Supplementary Table EV1 to explicitly flag high-confidence candidates passing a strict false discovery rate threshold adjusted via the Benjamini–Hochberg procedure (FDR-adjusted *p* < 0.05).

### Western blot analysis

Protein concentration determination and Western blotting were performed as detailed in our microbial iCLIP2 protocol (Stoffel *et al*., 2025). Primary antibody: mouse anti-Gfp (1:2000; Roche, 11814460001). Secondary antibody: HRP-conjugated anti-mouse (1:5000; Promega, W4021).

### Radioactive UV crosslinking RNA-binding assays

For UV-crosslinking of Rrm4-Gfp-RNA complexes, 150 mL sporidia (OD_600_ = 0.5) and/or 150 mL hyphae culture (OD_600_ = 0.5; 6 h.p.i.) were used. The PNK assays, as well as RNase treatment, are detailed in the microbial iCLIP2 protocol tailor-made for Rrm4 (Stoffel *et al*., 2025). The screen was visualized by a Typhoon™ laser scanner (Cytiva), according to the manufacturer’s instructions.

### Bioinformatic analysis of potential Ssd1 mRNA targets

#### RIP-seq Ssd1-G versus iCLIP2 Rrm4-G

*N. crassa* GUL-1 RIP-seq data (Data ref: Herold *et al*., 2021), restricted to significantly enriched mRNAs (n = 1,048), were used to identify *U. maydis* orthologs via g:Profiler and the associated R package *gprofiler2* (Kolberg *et al*, 2023; Kolberg *et al*, 2020), resulting in 487 targets. These identified targets (n = 487) were subsequently compared to transcripts containing functional binding sites (RRM12-BS and/or RRM123-BS) of Rrm4 (n = 1,630; Data ref: Stoffel *et al*., 2026).

#### Transcriptome-wide Ssd1 motif analysis

The Regulatory Sequence Analysis Tool (RSAT, Santana-Garcia *et al*., 2022) was used to search for the Ssd1 binding motif (5’-CNYUCNYU-3’) across all annotated protein-encoding transcripts (n = 7,049) in *U. maydis*. For this analysis, the 5’- and 3’-untranslated sequences (UTRs) were defined as 300 nucleotides up- and down-stream of the open reading frame (ORF), respectively. Transcripts containing at least two instances of the motif (n = 1,278) were then compared to functional binding sites containing targets of Rrm4 (RRM12-BS and RRM123-BS; n = 1,630). This subset of co-regulated transcripts was subsequently analyzed for functional enrichment using Gene Ontology (GO) term analysis.

### Structure prediction by AlphaFold3

The structural modelling was generated by AlphaFold3 (Abramson *et al*, 2024), using default settings and the following Uniprot identifiers: Rrm4 (A0A0D1DWZ5), Ssd1 (A0A0D1EAA3), Upa2 (A0A0D1E015), Upa1 (A0A0D1DRJ3), Rrm71 (A0A0D1CFN7), Upf1 (A0A0D1EBS5). Superpositions and visualization were performed using PyMOL (The PyMOL Molecular Graphics System, Version 2.1.) for the *U. maydis* Ssd1 and the yeast homolog Ssd1p (P24276) with adapted domain description (Bayne *et al*., 2022). For superpositions, *U. maydis* Upf1 (A0A0D1EBS5) and the human homolog UPF1 (Q92900) were used. Detailed domain annotation was adapted from (Langer *et al*., 2024).

### Yeast three-hybrid (Y3H) assay

The Y3H system (Fig. 4H) utilized an RNA bait comprising the MS2 stem-loop structure fused to the target RNA sequences: either three repeats of the *gsc1* 5′-UTR motif ([CGTTCCTT]_3_; Fig. 4G) or six repeats of the Khd4-specific control motif ([AUACCC]_6_) (Vollmeister *et al*., 2009). The RNA bait is anchored to the promoter region via the LexA-MS2 coat protein fusion (MS2-CP; SenGupta *et al*., 1996; Stumpf *et al*, 2008). Prey proteins, including *S. cerevisiae* Ssd1 (amino acids 1–862; Wanless *et al*., 2014), *U. maydis* Ssd1 (amino acids 1-1021), and the *U. maydis* control protein Khd4 (amino acids 1-1281), were expressed as fusion proteins with a C-terminal Gfp and the Gal4 activation domain (Gal4-AD). *S. cerevisiae* cells (L40-coat; SenGupta *et al*., 1996) were co-transformed with the corresponding bait and prey plasmids. Transformants were grown on SC control plates (medium lacking uracil and leucine) to maintain selection for both plasmids. To test for RNA-protein interactions, serial dilutions of the co-transformants were spotted onto SC selection plates (medium additionally lacking histidine and supplemented with 1 mM 3-aminotriazole) and incubated at 28 °C for 5 days.

For quantitative analysis, the relative β-galactosidase activity of the liquid yeast cultures was determined using a fluorogenic substrate. To account for variations in cell density, Gfp fluorescence of the Gal4-AD-Gfp-tagged fusion proteins was first normalized to the optical density at 600 nm (OD_600_) of the respective cultures. Enzyme activity is therefore given relative to this normalized Gfp fluorescence intensity (ΔRFUGal per minute per RFUGfp/OD_600_) to accurately account for differences in protein expression. Measurements were performed on three independent transformant colonies.

### Bioinformatic tools and statistical analysis

The prediction of potential protein-interaction networks and GO term analysis was determined by the use of STRING (https://string-db.org/, version 12.0, Szklarczyk *et al*, 2023) and g:Profiler, considering an adjusted p-value ≤0.05 as statistically significant. Additional orthology analyses were performed using the webpage-based g:Profiler and through the respective R package (*gprofiler2*, Kolberg *et al*., 2023; Kolberg *et al*., 2020). Continuous quantitative datasets were tested for normality using the Shapiro-Wilk test to determine the appropriate statistical approach.

#### Parametric Testing

For datasets meeting normality assumptions, two-tailed paired or unpaired Student’s t-tests were employed for comparisons between two groups. For multi-group comparisons, a One-Way ANOVA followed by Tukey’s HSD post-hoc test was utilized. In experiments requiring fixed control pairwise comparisons, such as evaluating multiple mutants independently against a single fixed reference control, paired t-tests were applied and adjusted using the Holm-Bonferroni correction. Additionally, quantitative yeast three-hybrid (Y3H) analyses were statistically evaluated using a Two-Way ANOVA followed by Tukey’s HSD post-hoc test.

#### Non-Parametric Testing

Non-normally distributed datasets, including measurements of hyphal cell length and empty sections, were evaluated using the non-parametric Kruskal-Wallis test. Significant findings were further analyzed using Dunn’s post-hoc test with a Bonferroni correction for multiple comparisons. For two-group comparisons of non-parametric data, such as relative protein abundance of ribosomal subunits, a two-tailed Wilcoxon test with Bonferroni correction was applied.

## Data availability statement

The mass spectrometry proteomics data have been deposited in the ProteomeXchange Consortium via the PRIDE (Perez-Riverol *et al*, 2025) partner repository with the dataset identifier PXD065013.

In accordance with FAIR (findable, accessible, interoperable, and reusable) data management principles, all datasets generated in this study, along with their associated metadata and computational workflows, have been compiled into an Annotated Research Context (ARC). The ARC is deposited and securely stored in the DataPLANT DataHUB infrastructure.

## Author contribution

KM, MT, JP, and LVW designed and performed the cell biological analyses, and conducted live-cell imaging, image processing, and quantitative analyses. MT generated *U. maydis* strains. MT performed initial co-IP/MS experiments identifying Ssd1. NKS, TL designed, performed, analyzed, and visualized comparative co-IP/MS under the guidance of KS and MF. NKS compared the Ssd1 RIP-seq/iCLIP2. LVW performed *in silico* RNA interactome analysis. KM, LVW, and MF wrote the cell biological part. NKS, TL, and MF wrote the proteomic part. The literature research and discussion are based on the PhD thesis of NKS. KM coordinated and MF directed the project. KS and MF acquired funding.

## Acknowledgments

We are especially grateful to Simone Krüger for performing outstanding preliminary phenotypic experiments and strain generation, as well as Dr. Carl Haag for excellent experimental coordination and Dr. Falk Butter for support during initial proteomic analysis. We acknowledge Drs. Heiner Schaal, Florian Altegoer, Kai Heimel, and lab members for critical proofreading of the manuscript and valuable input. We thank Drs. Alexander Steffen, Franziska Kuhnert, Marten Exerkate, Sainath Shanmugasundaram, Elena Henkel, and Lea Geißl for enthusiastic discussion regarding comparative proteomics and data analysis. In addition, we are grateful to Caroline Downes, Maximilian Neumann, and Marie Wittmann for their support regarding phenotypic analysis of the RRM mutants. The PhD theses of Dr. Markus Tulinski and Nina Kim Stoffel served as foundational templates for developing the manuscript. This research was generously supported by grants from the DFG under Germany’s Excellence Strategy EXC-2048/1 - project ID 39068111 to MF, DFG-FOR2333-TP03 to MF and DFG-SFB1535 - project ID 458090666 to MF (project A03) as well as DFG-SFB1208 - project ID 267205415 to MF (project A09) and to TL/KS (central project Z01; MS / proteome core facility). Furthermore, the Graduate School Molecules of Infection MOI-V provided funding to MF and JP. The funders had no role in study design, data collection and analysis, decision to publish, or preparation of the manuscript.

## Expanded View Figures

**Fig. EV1.**
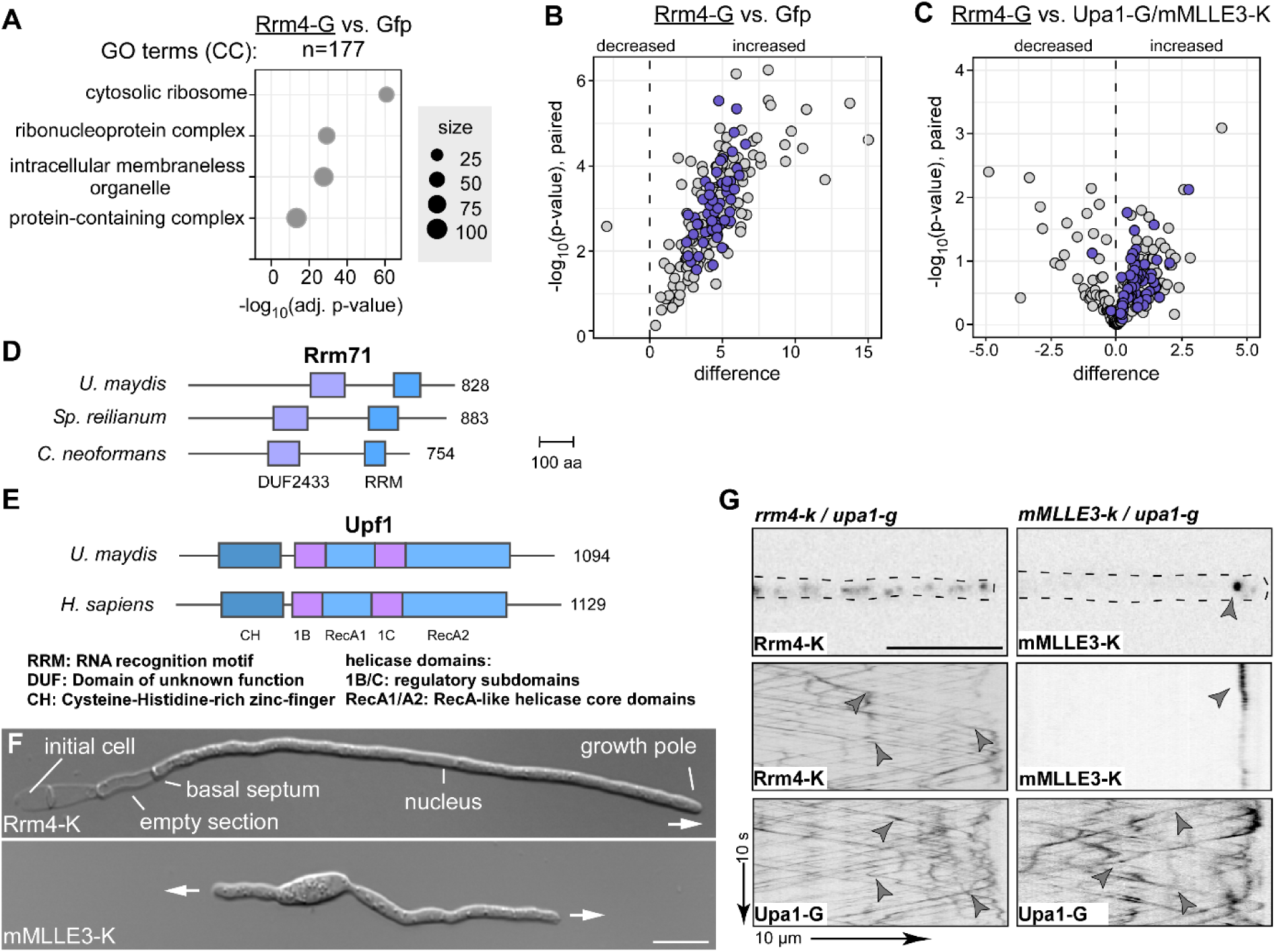
Rrm4-G protein interactome. (**A**) Gene Ontology (GO) enrichment analysis of Cellular Component (CC) terms for proteins enriched in Rrm4-G relative to Gfp (n = 177), based on g:Profiler (adjusted p-value < 0.05; 110). (**B-C**) Volcano plots of co-IP MS comparing Rrm4-G to (B) Gfp (C) Upa1-G/mMLLE3-K. Ribosomal proteins are highlighted in slate blue. Note that this panel displays the identical dataset shown in Figure 1D (Rrm4-G vs. Upa1-G/mMLLE3-K). While Figure 1D highlights specific non-ribosomal mRNP transport interactors for visual clarity, this plot highlights the entire population of co-purifying ribosomal proteins (slate blue) to visualize their collective enrichment. (**D**) Predicted domain architecture of the RNA-binding protein Rrm71 (UMAG_06226), showing a canonical RRM and a DUF2433 domain (Domain of Unknown Function 2433). (**E**) Domain organization of the nonsense-mediated decay factor Upf1 (UMAG_11428), displaying N-terminal CH (Cysteine-Histidine-rich zinc-finger) domain, followed by domain 1B, the core catalytic ATPase/helicase domains RecA1 and RecA2, and domain 1C (47). *U. maydis* Upf1 domain architecture is based on structural superposition with the human UPF1 (47). (**F**) Representative DIC images comparing hyphae (6 h.p.i.) expressing Rrm4-K/Upa1-G versus the mutant mMLLE3-K/Upa1-G. **(G)** Corresponding micrographs and kymographs for the strains shown in (F). While wild-type Rrm4-K forms processive particles, the mMLLE3 mutation disrupts shuttling, resulting in static signals at the hyphal tip. Kymographs show particle movement over 10 µm in 10 s. Scale bar, 10 µm.

**Fig. EV2.**
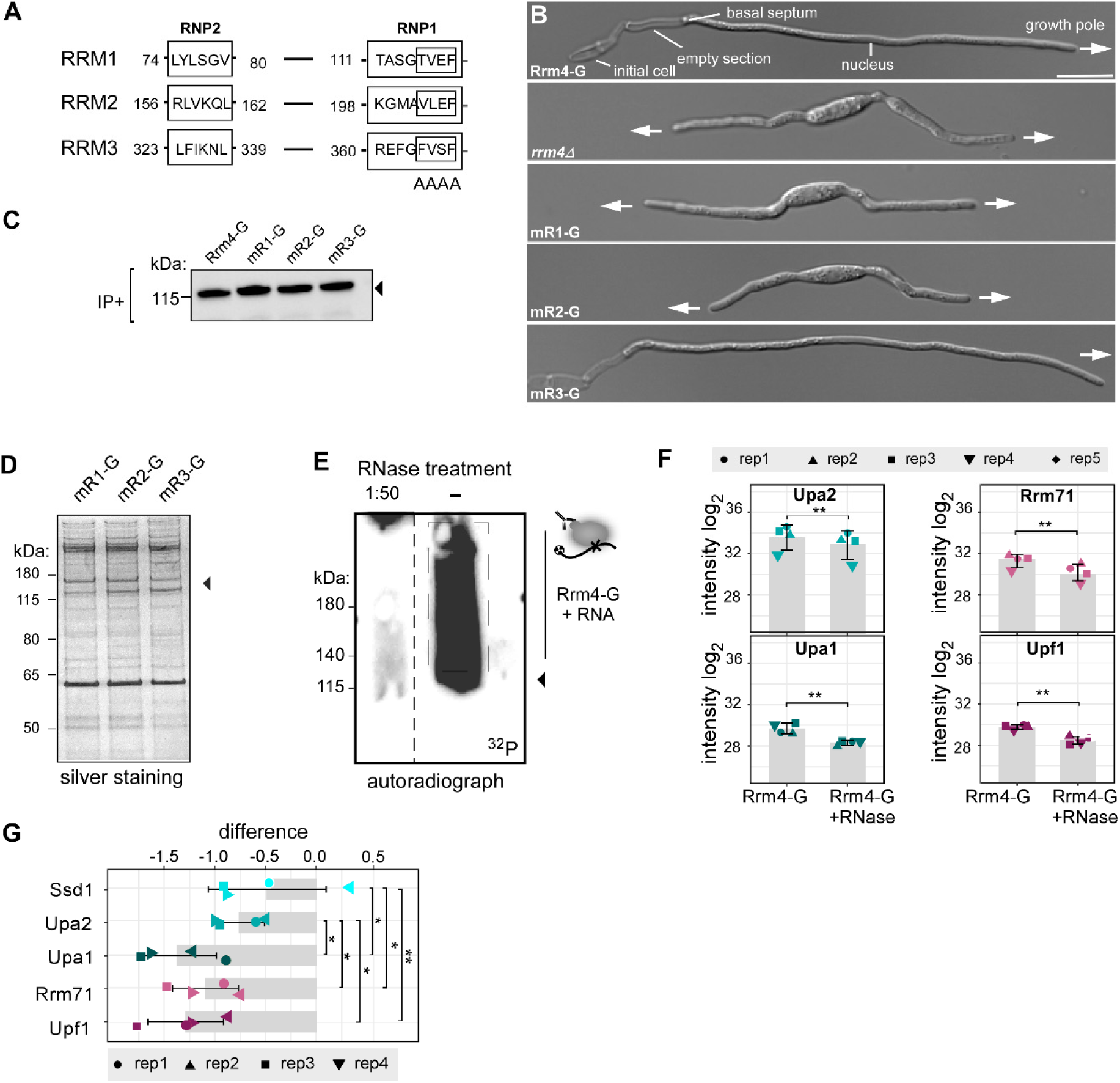
Functional and biochemical characterization of RRM mutants. (**A**) Schematic of the RNP2 and RNP1 motifs within RRMs 1–3 of Rrm4. Alanine mutations (→AAAA) in the respective motifs are indicated (Becht *et al*., 2006). (**B**) Representative DIC images showing the hyphal cells 6 h.p.i. of the indicated *rrm4* mutant strains. Scale bar, 10 µm. (C) Western blot analysis of Rrm4-G, mR1-G, mR2-G, and mR3-G from immunoprecipitated (IP+) samples. Equal amounts of total protein extract were loaded for each immunoprecipitation. (**D**) Silver-stained SDS-PAGE of co-IPs mR1-G, mR2-G, and mR3-G. (**E**) Autoradiograph of radioactively-labeled UV-crosslinked Rrm4-G–RNA complexes with and without RNase treatment. (**F**) Scatterplots of log₂ intensity values from co-IP MS analysis comparing Rrm4-G with and without RNase treatment (paired Student’s t-test, four biological replicates). (**G**) Scatter plot of individual replicate differences (Rrm4-G ± RNase) for selected interactors (n = 4; Data represent mean ± SD). Brackets denote statistically significant differences in RNase sensitivity between interactors, evaluated using a repeated-measures one-way ANOVA followed by Tukey’s HSD post-hoc test. Significance levels: * p < 0.05, ** p < 0.01.

**Fig. EV3.**
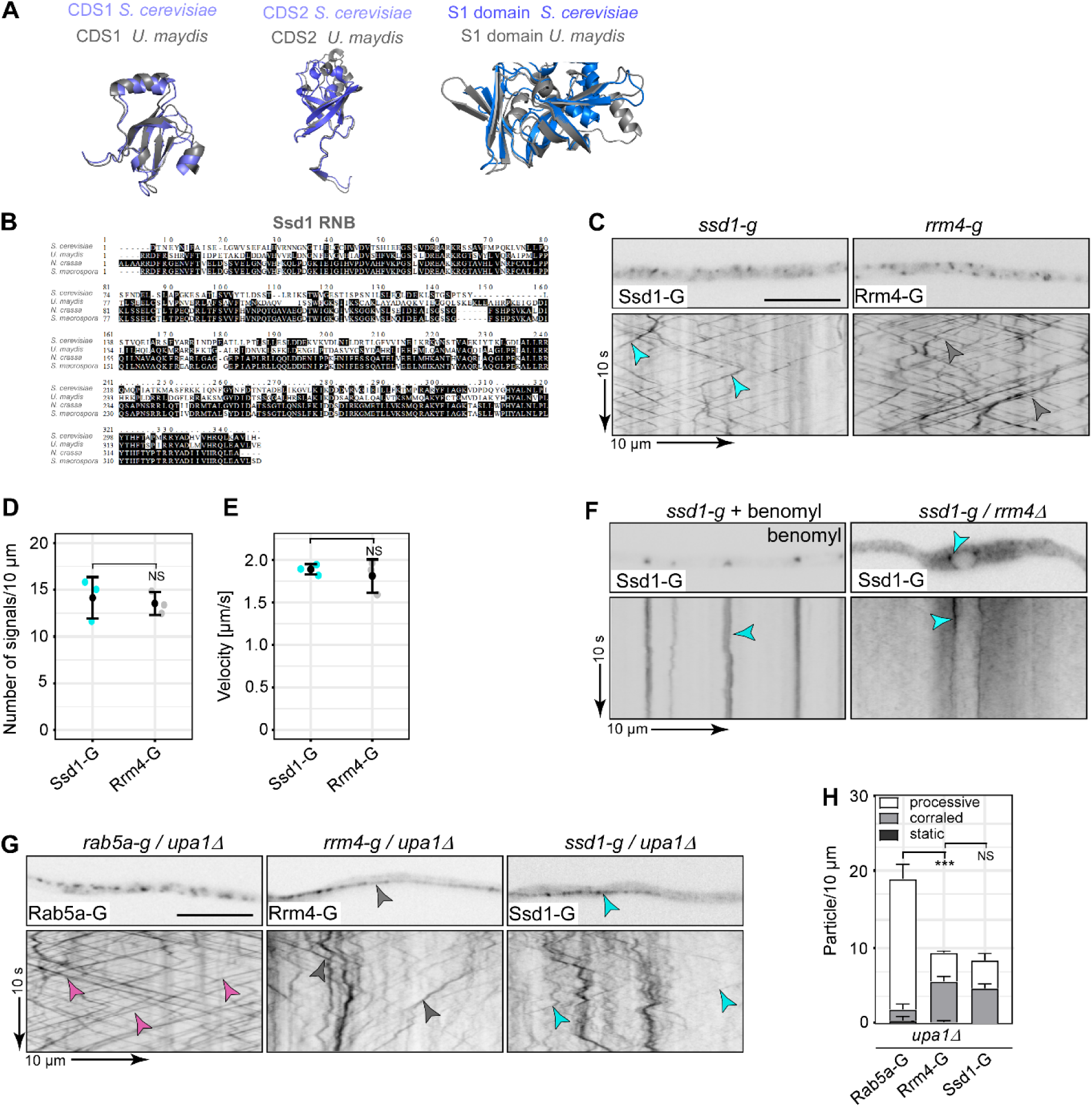
Bidirectional shuttling of Ssd1-G is dependent on Rrm4. (**A**) Superimposition of *S. cerevisiae* Ssd1 domains (colored) with *U. maydis* Ssd1 domains (grey). The *S. cerevisiae* Ssd1 domain structure is adapted from Bayne *et al*., 2022, while the *U. maydis* Ssd1 structure was predicted by AlphaFold3 (Abramson *et al*., 2024). (**B**) Sequence alignment of the Ssd1 RNB domain from *S. cerevisiae*, *N. crassa*, *S. macrospora*, and *U. maydis*, generated with ClustalW (Larkin *et al*, 2007). The RNB domain shares 35% sequence identity, indicating strong conservation. (**C**) Micrographs (inverted fluorescence image; Scale bar, 10 μm) and corresponding kymographs showing the movement of Ssd1-G and Rrm4-G particles in hyphae (6 h.p.i). Quantification of data from (C), showing (**D**) the number of moving particles and (**E**) their velocities. Data represent mean ± SD from n = 3 independent biological replicates (*N* >10; unpaired Student’s t-test; NS, not significant). (**F**) Kymographs showing loss of Ssd1-G motility upon treatment with the microtubule inhibitor benomyl and perinuclear localization of Ssd1-G in *rrm4Δ* deletion strain. (**G**) Kymographs showing reduced travel distance of Rrm4-G and Ssd1-G (arrowheads) compared to Rab5a-G in *upa1Δ* background. (**H**) Quantification of particle trajectories (processive, corralled, static per 10 µm) from (G). Data represent mean ± SD (n = 3, *N* >10 cells analyzed per replicate). Statistical significance across groups for total processive particles was evaluated using a one-way ANOVA followed by Tukey’s HSD post-hoc test. Significance level: *** p < 0.001.

**Fig. EV4.**
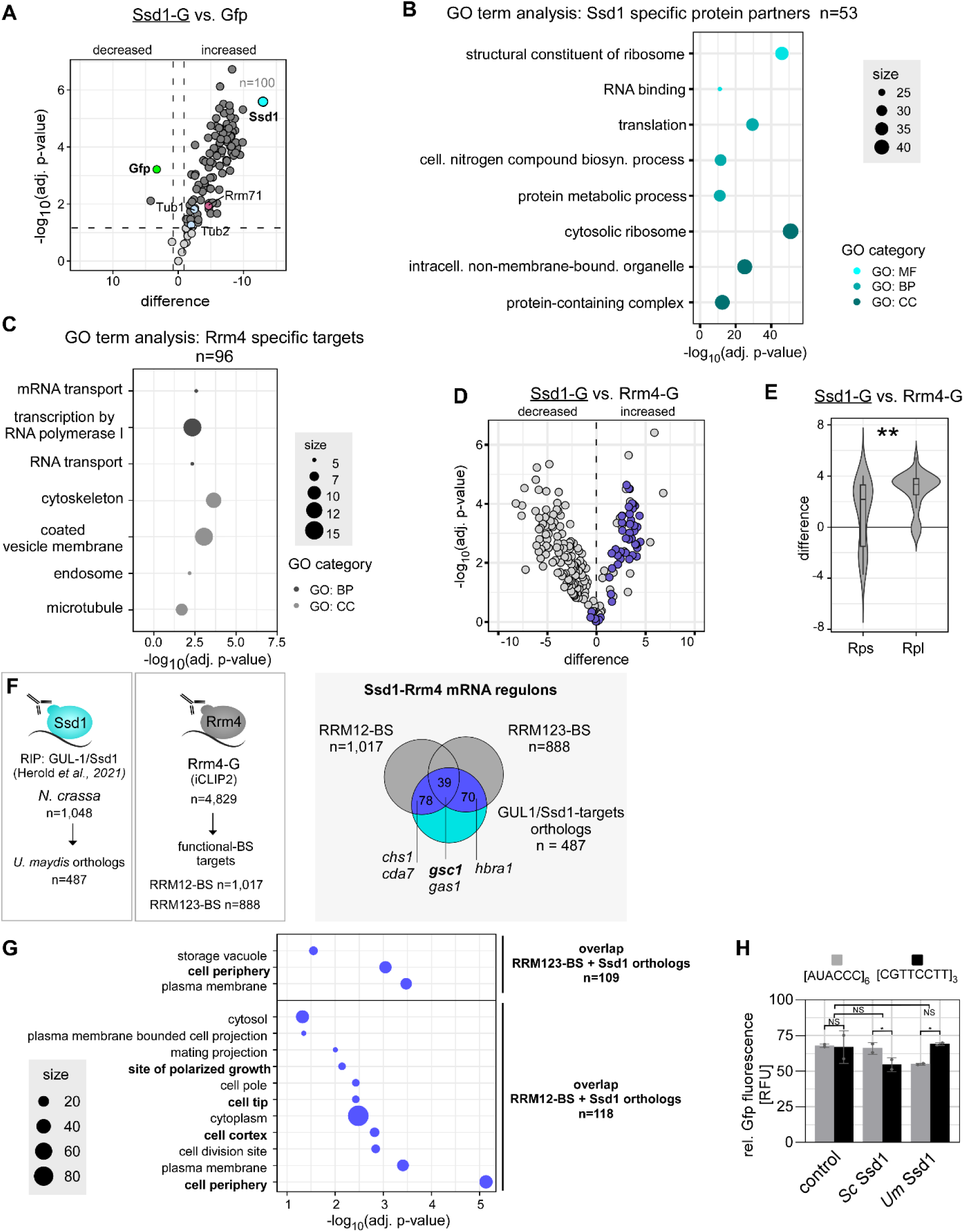
Rrm4 and Ssd1 reveal differential ribosomal association and shared mRNA regulons. (**A**) Volcano plot of co-IP MS Ssd1-G versus Gfp (five biological replicates). (**B**) Gene Ontology (GO) analysis of terms for proteins enriched in Ssd1-G (n = 53; difference > 1; - log_10_[p-value] > 1.3) relative to Rrm4-G. Note that Gene Ontology enrichment for ribosome-associated terms reflects an association with translationally stalled or repressed ribosomes, as further supported by the significant depletion of active translation elongation factors shown in C. (**C**) GO analysis of Rrm4-G-enriched targets compared to Ssd1-G (n = 96). (**D**) Volcano plot of co-IP MS Ssd1-G versus Rrm4-G. Ribosomal proteins are highlighted in slate blue. (**E**) Violin plots depicting relative protein abundance of ribosomal proteins from the small (Rps) and large (Rpl) subunits in Ssd1-G versus Rrm4-G. Statistical significance was assessed using a two-tailed Wilcoxon test with Bonferroni correction (**p<0.01). (**F**) Venn diagram comparing *U. maydis* orthologues (n = 487) of *N. crassa* GUL-1/Ssd1 RIP-seq targets (n = 1,048 genes) with Rrm4 target mRNAs containing functional binding sites (RRM12-BS, n = 1,017; RRM123-BS, n = 888) identified via iCLIP2. Intersecting datasets define a shared core regulon of 118 (RRM12-BS) and 109 (RRM123-BS) transcripts. Note that 78.2% (n = 381) of these Ssd1 RIP-seq orthologues also contain at least two bioinformatic RSAT Ssd1-binding motifs (CNYUCNYU) as analyzed in Fig. 4D. **(G)** Gene Ontology (GO) analysis of Cellular Component (CC) terms for the overlapping target mRNAs containing Ssd1 orthologue binding and functional RRM123-BS (n = 109) or RRM12-BS (n = 118). **(H)** Relative Gfp fluorescence intensities (RFU) of the Y3H prey fusion proteins (control, *Sc* Ssd1, and *Um* Ssd1) co-expressed with the indicated RNA baits ([AUACCC]_6_ and [CGTTCCTT]_3_). To account for variations in cell density, Gfp fluorescence was calculated relative to the optical density at 600 nm (OD_600_) of the liquid yeast cultures (RFU/OD_600_). These values were subsequently used to normalize the relative β-galactosidase reporter activities shown in Fig. 4J to account for differences in protein expression. Data represent mean ± SD from three independent transformant colonies (n = 3). Statistical significance was evaluated using a two-way ANOVA followed by Tukey’s HSD post-hoc test (NS, not-significant; *** p < 0.001).

**Fig. EV5.**
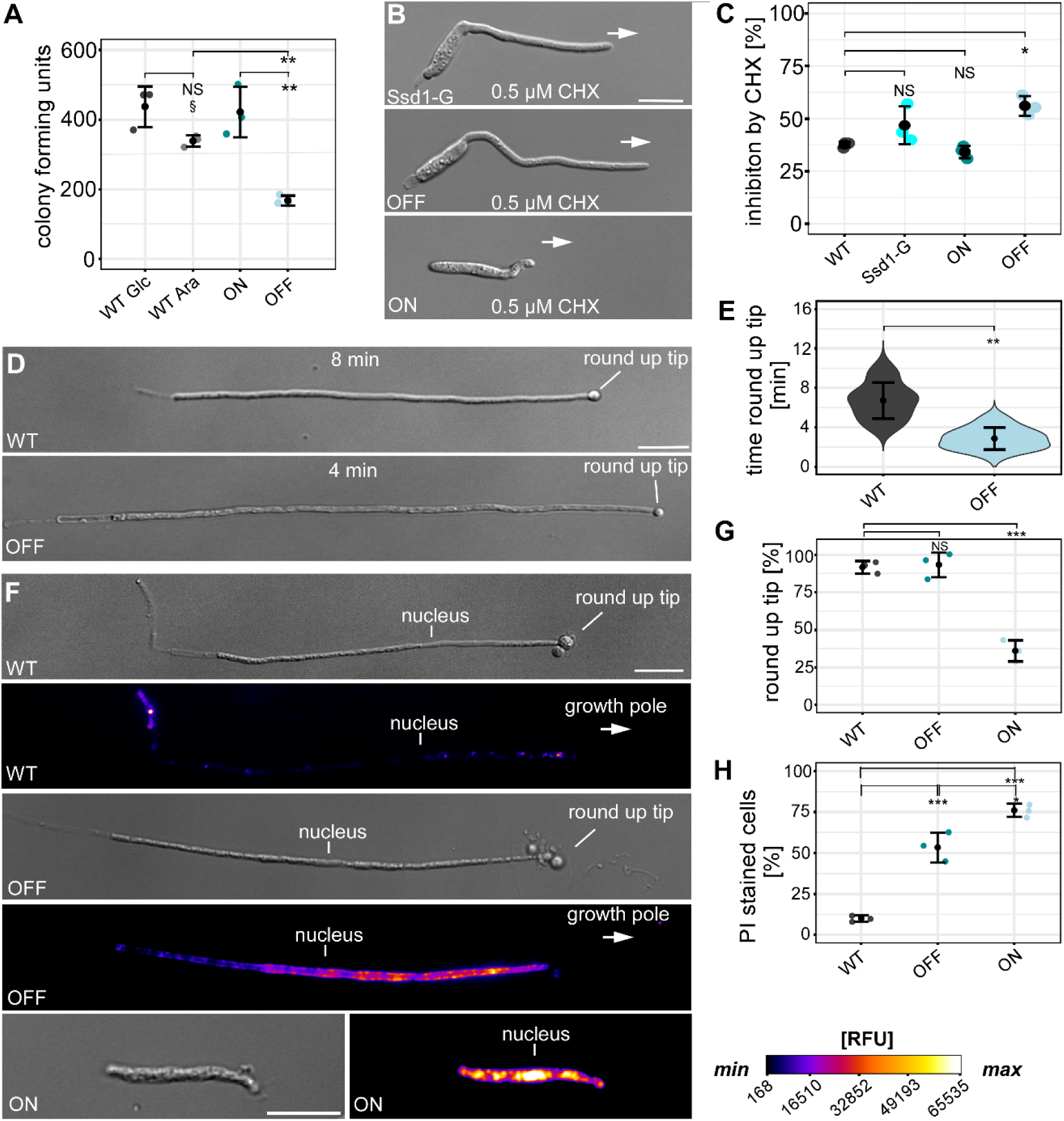
Depletion of Ssd1 decreases cell wall stability. (**A**) Quantification of colony formation five days after protoplast-induced cell wall removal of the indicated strains. Equal amounts of protoplasts were generated and transformed with a self-replicating plasmid conferring hygromycin resistance. Data represent mean ± SD (n = 4). Statistical significance across the four groups was evaluated using a one-way ANOVA followed by Tukey’s HSD post-hoc test (§; *p*=0.0626). (**B**) Representative DIC images of hyphae treated with 0.5 µM cycloheximide (CHX). CHX was added at 2 h.p.i., and growth was measured after additional 4 h. White arrows indicate the direction of the hyphal growth pole. Scale bar, 10 µm. (**C**) Quantification of growth inhibition from the CHX treatment. Data represent mean ± SD (n = 4; *N* > 30). Statistical significance across the groups was evaluated using a one-way ANOVA followed by Tukey’s HSD post-hoc test. (**D**) Representative images showing the morphology of hyphal tips 6 h.p.i. (NM-Glc; OFF) at different time points during treatment with cell wall-degrading enzymes. (**E**) Violin plots quantifying the time required until hyphal tips begin to round during enzyme treatment. Internal markers denote the median with interquartile range (IQR) (n = 3; N > 30 cells analyzed per condition). Statistical comparison was performed using an unpaired Student’s *t*-test. (**F**) Inverted micrographs of hyphae 6 h.p.i. after treatment with cell wall-degrading enzymes and staining with propidium iodide (PI) to visualize cell death resulting from cell wall breakdown. (**G**) Percentage of hyphae exhibiting rounded tips after 20 minutes of treatment with cell wall-degrading enzymes. Data represent mean ± SD from n = 3 independent biological replicates (*N* = 30). Statistical significance across the three groups (WT, OFF, ON) was evaluated using a one-way ANOVA followed by Tukey’s HSD post-hoc test. (**H**) Percentage of PI-positive (dead) cells after 20 min of enzyme treatment, confirming that Ssd1 depletion compromises cell integrity. Data represent mean ± SD from n = 3 independent biological replicates (*N* = 30). Statistical significance across the three groups (WT, OFF, ON) was evaluated using a one-way ANOVA followed by Tukey’s HSD post-hoc test (NS, not significant, ** p < 0.01, *** p < 0.001). Scale bars, 10 µm.

## References

Abramson J, Adler J, Dunger J, Evans R, Green T, Pritzel A, Ronneberger O, Willmore L, Ballard AJ, Bambrick J et al (2024) Accurate structure prediction of biomolecular interactions with AlphaFold 3. Nature 630: 493–500

Afroz T, Cienikova Z, Clery A, Allain FHT (2015) One, Two, Three, Four! How multiple RRMs read the genome sequence. Methods Enzymol 558: 235–278

Bauer VA, Koppers M (2025) Multi-organelle-mediated mRNA localization in neurons and links to disease. Curr Opin Genet Dev 92: 102332

Baumann S, König J, Koepke J, Feldbrügge M (2014) Endosomal transport of septin mRNA and protein indicates local translation on endosomes and is required for correct septin filamentation. EMBO Rep 15: 94–102

Baumann S, Pohlmann T, Jungbluth M, Brachmann A, Feldbrügge M (2012) Kinesin-3 and dynein mediate microtubule-dependent co-transport of mRNPs and endosomes. J Cell Sci 125: 2740–2752

Bayne RA, Jayachandran U, Kasprowicz A, Bresson S, Tollervey D, Wallace EWJ, Cook AG (2022) Yeast Ssd1 is a non-enzymatic member of the RNase II family with an alternative RNA recognition site. Nucleic Acids Res 50: 2923–2937

Becht P, König J, Feldbrügge M (2006) The RNA-binding protein Rrm4 is essential for polarity in *Ustilago maydis* and shuttles along microtubules. J Cell Sci 119: 4964–4973

Becht P, Vollmeister E, Feldbrügge M (2005) Role for RNA-binding proteins implicated in pathogenic development of *Ustilago maydis*. Euk Cell 4: 121–133

Bertoldo JB, Müller S, Hüttelmaier S (2023) RNA-binding proteins in cancer drug discovery. Drug Discov Today 28: 103580

Boehm V, Wallmeroth D, Wulf PO, Popp O, Teixeira Alves LG, Reinecke L, Riedel M, Wyler E, Franitza M, Becker K et al (2025) Rapid UPF1 depletion illuminates the temporal dynamics of the NMD-regulated human transcriptome. Mol Cell 85: 3524–3546 e3512

Böhl F, Kruse C, Frank A, Ferring D, Jansen RP (2000) She2p, a novel RNA-binding protein tethers *ASH1* mRNA to the Myo4p myosin motor via She3p. EMBO J 19: 5514–5524

Bottin A, Kämper J, Kahmann R (1996) Isolation of a carbon source-regulated gene from *Ustilago maydis*. Mol Gen Genet 253: 342–352

Bourke AM, Schwarz A, Schuman EM (2023) De-centralizing the Central Dogma: mRNA translation in space and time. Mol Cell 83: 452–468

Brachmann A, Weinzierl G, Kämper J, Kahmann R (2001) Identification of genes in the bW/bE regulatory cascade in *Ustilago maydis*. Mol Microbiol 42: 1047–1063

Bronicki LM, Jasmin BJ (2013) Emerging complexity of the HuD/ELAVl4 gene; implications for neuronal development, function, and dysfunction. RNA 19: 1019–1037

Brul S, Nussbaum J, Dielbandhoesing SK (1997) Fluorescent probes for wall porosity and membrane integrity in filamentous fungi. J Microbiol Meth 28: 169–178

Chen X, Mayr C (2022) A working model for condensate RNA-binding proteins as matchmakers for protein complex assembly. RNA 28: 76–87

Cioni JM, Lin JQ, Holtermann AV, Koppers M, Jakobs MAH, Azizi A, Turner-Bridger B, Shigeoka T, Franze K, Harris WA et al (2019) Late endosomes act as mRNA translation platforms and sustain mitochondria in axons. Cell 176: 56–72 e15

Clery A, Blatter M, Allain FH (2008) RNA recognition motifs: boring? Not quite. Curr Opin Struct Biol 18: 290–298

Corley M, Burns MC, Yeo GW (2020) How RNA-binding proteins interact with RNA: molecules and mechanisms. Mol Cell 78: 9–29

Dalla Costa I, Buchanan CN, Zdradzinski MD, Sahoo PK, Smith TP, Thames E, Kar AN, Twiss JL (2021) The functional organization of axonal mRNA transport and translation. Nat Rev Neurosci 22: 77–91

Das S, Vera M, Gandin V, Singer RH, Tutucci E (2021) Intracellular mRNA transport and localized translation. Nat Rev Mol Cell Biol 22: 483–504

Dassi E (2017) Handshakes and Fights: The Regulatory Interplay of RNA-Binding Proteins. Front Mol Biosci 4: 67

De Pace R, Ghosh S, Ryan VH, Sohn M, Jarnik M, Rezvan Sangsari P, Morgan NY, Dale RK, Ward ME, Bonifacino JS (2024) Messenger RNA transport on lysosomal vesicles maintains axonal mitochondrial homeostasis and prevents axonal degeneration. Nat Neurosci 27: 1087–1102

Deng Y, Singer RH, Gu W (2008) Translation of *ASH1* mRNA is repressed by Puf6p-Fun12p/eIF5B interaction and released by CK2 phosphorylation. Genes Dev 22: 1037–1050

Devan SK, Schott-Verdugo S, Müntjes K, Bismar L, Reiners J, Hachani E, Schmitt L, Hoppner A, Smits SH, Gohlke H et al (2022) A MademoiseLLE domain binding platform links the key RNA transporter to endosomes. PLoS Genet 18: e1010269

Devan SK, Shanmugasundaram S, Müntjes KM, Smits SHJ, Altegoer F, Feldbrügge M (2024) Deciphering the RNA-binding protein network during endosomal mRNA transport. Proc Natl Acad Sci U S A 121: e2404091121

Dürrenberger F, Kronstad J (1999) The *ukc1* gene encodes a protein kinase involved in morphogenesis, pathogenicity and pigment formation in *Ustilago maydis*. Mol Gen Genet 261: 281–289

Dutcher HA, Gasch AP (2024) Investigating the role of RNA-binding protein Ssd1 in aneuploidy tolerance through network analysis. RNA 31: 100–112

Dwivedi V, Katagade V, Halder S, Sudhakaran J, Anjana T, Ratnaparkhi GS, Seshadri V, Ratnaparkhi A (2026) Mon1-Rab7 axis is essential for transport, localization and anchoring of oskar mRNA. bioRxiv

Ebersberger S, Hipp C, Mulorz MM, Buchbender A, Hubrich D, Kang HS, Martinez-Lumbreras S, Kristofori P, Sutandy FXR, Llacsahuanga Allcca L et al (2023) FUBP1 is a general splicing factor facilitating 3’ splice site recognition and splicing of long introns. Mol Cell 83: 2653–2672 e2615

Escalante LE, Hose J, Howe H, Paulsen N, Place M, Gasch AP (2024) Premature aging in aneuploid yeast is caused in part by aneuploidy-induced defects in Ribosome Quality Control. bioRxiv

Fradera-Sola A, Nischwitz E, Bayer ME, Luck K, Butter F (2023) RNA-dependent interactome allows network-based assignment of RNA-binding protein function. Nucleic Acids Res 51: 5162–5176

Gank KD, Yeaman MR, Kojima S, Yount NY, Park H, Edwards JE, Jr., Filler SG, Fu Y (2008) SSD1 is integral to host defense peptide resistance in *Candida albicans*. Eukaryot Cell 7: 1318–1327

Gebauer F, Schwarzl T, Valcarcel J, Hentze MW (2021) RNA-binding proteins in human genetic disease. Nat Rev Genet 22: 185–198

Gerstberger S, Hafner M, Tuschl T (2014) A census of human RNA-binding proteins. Nat Rev Genet 15: 829–845

Hall RA, Wallace EWJ (2022) Post-transcriptional control of fungal cell wall synthesis. Cell Surf 8: 100074

He S, Valkov E, Cheloufi S, Murn J (2023) The nexus between RNA-binding proteins and their effectors. Nat Rev Genet 24: 276–294

Hennig J, Militti C, Popowicz GM, Wang I, Sonntag M, Geerlof A, Gabel F, Gebauer F, Sattler M (2014) Structural basis for the assembly of the Sxl-Unr translation regulatory complex. Nature 515: 287–290

Herold I, Kowbel D, Delgado-Alvarez DL, Garduno-Rosales M, Mourino-Perez RR, Yarden O (2019) Transcriptional profiling and localization of GUL-1, a COT-1 pathway component, in *Neurospora crassa*. Fungal Genet Biol 126: 1–11

Herold I, Yarden O (2017) Regulation of *Neurospora crassa* cell wall remodeling via the cot-1 pathway is mediated by gul-1. Curr Genet 63: 145–159

Herold I, Zolti A, Garduno-Rosales M, Wang Z, Lopez-Giraldez F, Mourino-Perez RR, Townsend JP, Ulitsky I, Yarden O (2021) The GUL-1 Protein Binds Multiple RNAs Involved in Cell Wall Remodeling and Affects the MAK-1 Pathway in Neurospora crassa. Front Fungal Biol 2: 672696

Higuchi Y, Ashwin P, Roger Y, Steinberg G (2014) Early endosome motility spatially organizes polysome distribution. J Cell Biol 204: 343–357

Hinnebusch AG, Ivanov IP, Sonenberg N (2016) Translational control by 5’-untranslated regions of eukaryotic mRNAs. Science 352: 1413–1416

Hose J, Escalante LE, Clowers KJ, Dutcher HA, Robinson D, Bouriakov V, Coon JJ, Shishkova E, Gasch AP (2020) The genetic basis of aneuploidy tolerance in wild yeast. Elife 9

Howard RJ, Aist JR (1980) Cytoplasmic microtubules and fungal morphogenesis: ultrastructural effects of methyl benzimidazole-2-ylcarbamate determined by freeze-substitution of hyphal tip cells. J Cell Biol 87: 55–64

Hu Z, Xia B, Postnikoff SD, Shen ZJ, Tomoiaga AS, Harkness TA, Seol JH, Li W, Chen K, Tyler JK (2018) Ssd1 and Gcn2 suppress global translation efficiency in replicatively aged yeast while their activation extends lifespan. Elife 7

Hüttelmaier S, Zenklusen D, Lederer M, Dictenberg J, Lorenz M, Meng X, Bassell GJ, Condeelis J, Singer RH (2005) Spatial regulation of beta-actin translation by Src-dependent phosphorylation of ZBP1. Nature 438: 512–515

Jankowski S, Pohlmann T, Baumann S, Müntjes KM, Devan SK, Zander S, Feldbrügge M (2019) The multi PAM2 protein Upa2 functions as novel core component of endosomal mRNA transport. EMBO Rep 24: e47381

Jansen JM, Wanless AG, Seidel CW, Weiss EL (2009) Cbk1 regulation of the RNA-binding protein Ssd1 integrates cell fate with translational control. Curr Biol 19: 2114–2120

Jung J, Ohk J, Kim H, Holt CE, Park HJ, Jung H (2023) mRNA transport, translation, and decay in adult mammalian central nervous system axons. Neuron 111: 650–668 e654

Jungfleisch J, Gebauer F (2025) RNA-binding proteins as therapeutic targets in cancer. RNA Biol 22: 1–8

Khong A, Parker R (2020) The landscape of eukaryotic mRNPs. RNA 26: 229–239

Kolberg L, Raudvere U, Kuzmin I, Adler P, Vilo J, Peterson H (2023) g:Profiler-interoperable web service for functional enrichment analysis and gene identifier mapping (2023 update). Nucleic Acids Res 51: W207–W212

Kolberg L, Raudvere U, Kuzmin I, Vilo J, Peterson H (2020) gprofiler2 -- an R package for gene list functional enrichment analysis and namespace conversion toolset g:Profiler. F1000Res 9

König J, Baumann S, Koepke J, Pohlmann T, Zarnack K, Feldbrügge M (2009) The fungal RNA-binding protein Rrm4 mediates long-distance transport of *ubi1* and *rho3* mRNAs. EMBO J 28: 1855–1866

König J, Julius C, Baumann S, Homann M, Göringer HU, Feldbrügge M (2007) Combining SELEX and yeast three-hybrid system for *in vivo* selection and classification of RNA aptamers. RNA 13: 614–622

Korn SM, Ulshofer CJ, Schneider T, Schlundt A (2021) Structures and target RNA preferences of the RNA-binding protein family of IGF2BPs: An overview. Structure 29: 787–803

Kurischko C, Kim HK, Kuravi VK, Pratzka J, Luca FC (2011) The yeast Cbk1 kinase regulates mRNA localization via the mRNA-binding protein Ssd1. J Cell Biol 192: 583–598

Lang B, Yang JS, Garriga-Canut M, Speroni S, Aschern M, Gili M, Hoffmann T, Tartaglia GG, Maurer SP (2021) Matrix-screening reveals a vast potential for direct protein-protein interactions among RNA binding proteins. Nucleic Acids Res 49: 6702–6721

Langer LM, Kurscheidt K, Basquin J, Bonneau F, Iermak I, Basquin C, Conti E (2024) UPF1 helicase orchestrates mutually exclusive interactions with the SMG6 endonuclease and UPF2. Nucleic Acids Res 52: 6036–6048

Larkin MA, Blackshields G, Brown NP, Chenna R, McGettigan PA, McWilliam H, Valentin F, Wallace IM, Wilm A, Lopez R et al (2007) Clustal W and Clustal X version 2.0. Bioinformatics 23: 2947–2948

Lee BH, Bang S, Lee SR, Jeon NL, Park HY (2022) Dynamics of axonal beta-actin mRNA in live hippocampal neurons. Traffic 23: 496–505

Lee HJ, Kim JM, Kang WK, Yang H, Kim JY (2015) The NDR Kinase Cbk1 Downregulates the Transcriptional Repressor Nrg1 through the mRNA-Binding Protein Ssd1 in Candida albicans. Eukaryot Cell 14: 671–683

Licatalosi DD (2016) Roles of RNA-binding Proteins and Post-transcriptional Regulation in Driving Male Germ Cell Development in the Mouse. Adv Exp Med Biol 907: 123–151

Lunde BM, Moore C, Varani G (2007) RNA-binding proteins: modular design for efficient function. Nat Rev Mol Cell Biol 8: 479–490

Mateos JL, Staiger D (2023) Toward a systems view on RNA-binding proteins and associated RNAs in plants: Guilt by association. Plant Cell 35: 1708–1726

Meze K, Axhemi A, Thomas DR, Doymaz A, Joshua-Tor L (2023) A shape-shifting nuclease unravels structured RNA. Nat Struct Mol Biol 30: 339–347

Miles S, Li LH, Melville Z, Breeden LL (2019) Ssd1 and the cell wall integrity pathway promote entry, maintenance, and recovery from quiescence in budding yeast. Mol Biol Cell 30: 2205–2217

Mitchell SF, Parker R (2014) Principles and properties of eukaryotic mRNPs. Mol Cell 54: 547–558

Modaffari D, Wallace EWJ, Sawin KE (2026) Endosomal hitchhiking and NDR kinase signaling coordinate SsdA-mRNP localization. bioRxiv: 2026.2004.2014.718127

Mulligan MR, Bicknell LS (2023) The molecular genetics of nELAVL in brain development and disease. Eur J Hum Genet 31: 1209–1217

Niessing D, Jansen RP, Pohlmann T, Feldbrügge M (2018) mRNA transport in fungal top models. Wiley Interdiscip Rev RNA 9: e1453

Nunez I, Rodriguez Pino M, Wiley DJ, Das ME, Chen C, Goshima T, Kume K, Hirata D, Toda T, Verde F (2016) Spatial control of translation repression and polarized growth by conserved NDR kinase Orb6 and RNA-binding protein Sts5. Elife 5

Olgeiser L, Haag C, Boerner S, Ule J, Busch A, Koepke J, König J, Feldbrügge M, Zarnack K (2019) The key protein of endosomal mRNP transport Rrm4 binds translational landmark sites of cargo mRNAs. EMBO Rep 20: e46588

Paquin N, Chartrand P (2008) Local regulation of mRNA translation: new insights from the bud. Trends Cell Biol 18: 105–111

Paquin N, Ménade M, Poirier G, Donato D, Drouet E, Chartrand P (2007) Local activation of yeast *ASH1* mRNA translation through phosphorylation of Khd1p by the casein kinase Yck1p. Mol Cell 26: 795–809

Peng Y, Gavis ER (2022) The *Drosophila* hnRNP F/H homolog Glorund recruits dFMRP to inhibit nanos translation elongation. Nucleic Acids Res 50: 7067–7083

Perez-Riverol Y, Bandla C, Kundu DJ, Kamatchinathan S, Bai J, Hewapathirana S, John NS, Prakash A, Walzer M, Wang S et al (2025) The PRIDE database at 20 years: 2025 update. Nucleic Acids Res 53: D543–D553

Pohlmann T, Baumann S, Haag C, Albrecht M, Feldbrügge M (2015) A FYVE zinc finger domain protein specifically links mRNA transport to endosome trafficking. Elife 4: e06041

Popovic D, Nijenhuis W, Kapitein LC, Pelkmans L (2020) Co-translational targeting of transcripts to endosomes. BioRxiv

Postma J, Künzel P, Wegmann S, Müntjes K, Devan SK, Sankaranarayanan S, Krueger S, Westhoff P, Wierckx N, van Wijlick L et al (2026) Endosomal mRNA transport coordinates local mitochondrial bioenergetics during polar fungal growth. PNAS *in press*

Pushpalatha KV, Besse F (2019) Local translation in axons: when membraneless RNP granules meet membrane-bound organelles. Front Mol Biosci 6: 129

Salogiannis J, Christensen JR, Songster LD, Aguilar-Maldonado A, Shukla N, Reck-Peterson SL (2021) PxdA interacts with the DipA phosphatase to regulate peroxisome hitchhiking on early endosomes. Mol Biol Cell 32: 492–503

Salogiannis J, Egan MJ, Reck-Peterson SL (2016) Peroxisomes move by hitchhiking on early endosomes using the novel linker protein PxdA. J Cell Biol 212: 289–296

Sankaranarayanan S, Haag C, Petzsch P, Kohrer K, Matuszynska A, Zarnack K, Feldbrügge M (2023a) The mRNA stability factor Khd4 defines a specific mRNA regulon for membrane trafficking in the pathogen *Ustilago maydis*. Proc Natl Acad Sci U S A 120: e2301731120

Sankaranarayanan S, Kwon S, Heimel K, Feldbrügge M (2023b) The RNA world of fungal pathogens. PLoS Pathog 19: e1011762

Santana-Garcia W, Castro-Mondragon JA, Padilla-Galvez M, Nguyen NTT, Elizondo-Salas A, Ksouri N, Gerbes F, Thieffry D, Vincens P, Contreras-Moreira B et al (2022) RSAT 2022: regulatory sequence analysis tools. Nucleic Acids Res 50: W670–W676

Sartorel E, Perez-Martin J (2012) The distinct interaction between cell cycle regulation and the widely conserved morphogenesis-related (MOR) pathway in the fungus *Ustilago maydis* determines morphology. J Cell Sci 125: 4597–4608

Schmeing S, Hart P (2024) Challenges in therapeutically targeting the RNA-recognition motif. Wiley Interdiscip Rev RNA 15: e1877

Schuster M, Kilaru S, Wösten HAB, Steinberg G (2025) Secretion and endocytosis in subapical cells support hyphal tip growth in the fungus *Trichoderma reesei*. Nat Commun 16: 4402

Schuster M, Martin-Urdiroz M, Higuchi Y, Hacker C, Kilaru S, Gurr SJ, Steinberg G (2016) Co-delivery of cell-wall-forming enzymes in the same vesicle for coordinated fungal cell wall formation. Nat Microbiol 1: 16149

SenGupta DJ, Zhang B, Kraemer B, Pochart P, Fields S, Wickens M (1996) A three-hybrid system to detect RNA-protein interactions *in vivo*. Proc Natl Acad Sci U S A 93: 8496–8501

Stein V, Blank-Landeshammer B, Müntjes K, Marker R, Teichert I, Feldbrügge M, Sickmann A, Kuck U (2020) The STRIPAK signaling complex regulates dephosphorylation of GUL1, an RNA-binding protein that shuttles on endosomes. PLoS Genet 16: e1008819

Steinberg G (2007) On the move: endosomes in fungal growth and pathogenicity. Nat Rev Microbiol 5: 309–316

Stoffel NK, Sankaranarayanan S, Muntjes K, Busch A, Konig J, Zarnack K, Feldbrugge M (2026) Dissecting the RNA-binding capacity of the multi-RRM protein Rrm4 essential for endosomal mRNA transport. Nucleic Acids Res 54

Stoffel NK, Sankaranarayanan S, Müntjes K, Kortel N, Busch A, Zarnack K, König J, Feldbrügge M (2025) Microbial iCLIP2: enhanced mapping of RNA-protein interaction by promoting protein and RNA stability. RNA 31: 258–272

Street LA, Rothamel KL, Brannan KW, Jin W, Bokor BJ, Dong K, Rhine K, Madrigal A, Al-Azzam N, Kim JK et al (2024) Large-scale map of RNA-binding protein interactomes across the mRNA life cycle. Mol Cell 84: 3790–3809 e3798

Stumpf CR, Opperman L, Wickens M (2008) Analysis of RNA-protein interactions using a yeast three-hybrid system. Methods Enzymol 449: 295–315

Szklarczyk D, Kirsch R, Koutrouli M, Nastou K, Mehryary F, Hachilif R, Gable AL, Fang T, Doncheva NT, Pyysalo S et al (2023) The STRING database in 2023: protein-protein association networks and functional enrichment analyses for any sequenced genome of interest. Nucleic Acids Res 51: D638–D646

Tanaka S, Yamada K, Yabumoto K, Fujii S, Huser A, Tsuji G, Koga H, Dohi K, Mori M, Shiraishi T et al (2007) *Saccharomyces cerevisiae* SSD1 orthologues are essential for host infection by the ascomycete plant pathogens *Colletotrichum lagenarium* and *Magnaporthe grisea*. Mol Microbiol 64: 1332–1349

Tebaldi T, Zuccotti P, Peroni D, Kohn M, Gasperini L, Potrich V, Bonazza V, Dudnakova T, Rossi A, Sanguinetti G et al (2018) HuD Is a neural translation enhancer acting on mTORC1-responsive genes and counteracted by the Y3 small non-coding RNA. Mol Cell 71: 256–270 e210

Thammahong A, Dhingra S, Bultman KM, Kerkaert JD, Cramer RA (2019) An Ssd1 homolog impacts trehalose and chitin biosynthesis and contributes to virulence in *Aspergillus fumigatus*. mSphere 4

Turner MS, Drew RH, Perfect JR (2006) Emerging echinocandins for treatment of invasive fungal infections. Expert Opin Emerg Drugs 11: 231–250

Vargas JNS, Sleigh JN, Schiavo G (2022) Coupling axonal mRNA transport and local translation to organelle maintenance and function. Curr Opin Cell Biol 74: 97–103

Vazquez-Carrada M, Shanmugasundaram S, Smits SHJ, van Wijlick L, Feldbrugge M (2026) Vesicle-coupled mRNA transport and translation govern intracellular organelle networking. EMBO Rep 27: 276–290

Vida TA, Emr SD (1995) A new vital stain for visualizing vacuolar membrane dynamics and endocytosis in yeast. J Cell Biol 128: 779–792

Vollmeister E, Haag C, Zarnack K, Baumann S, König J, Mannhaupt G, Feldbrügge M (2009) Tandem KH domains of Khd4 recognize AUACCC and are essential for regulation of morphology as well as pathogenicity in *Ustilago maydis*. RNA 15: 2206–2218

Wanless AG, Lin Y, Weiss EL (2014) Cell morphogenesis proteins are translationally controlled through UTRs by the Ndr/LATS target Ssd1. PLoS One 9: e85212

Zander S, Baumann S, Weidtkamp-Peters S, Feldbrügge M (2016) Endosomal assembly and transport of heteromeric septin complexes promote septin cytoskeleton formation. J Cell Sci 129: 2778–2792

Zilio E, Schlegel T, Zaninello M, Rugarli EI (2025) The role of mitochondrial mRNA translation in cellular communication. J Cell Sci 138

