## Supplementary Tables 1-4 for "RRM-dependent protein interactome of the endosomal RNA transporter Rrm4 defines cargo mRNP regulons"


Table of content:


*Appendix Table S1: Description of U. maydis strains used in this study* ... *2*

*Appendix Table S2: Description of plasmids generated for U. maydis strain generation* ... *4*

*Appendix Table S3: Description of S. cerevisiae plasmid combinations used for Y3H assays* ... *5*

*Appendix Table S4: Description of plasmids used for S. cerevisiae Y3H assays* ... *6*

### Appendix Table S1: Description of *U. maydis* strains used in this study

| Strain name with code | Locus | Progenitor strain | Short description |
| --- | --- | --- | --- |
| AB33<br>(UMa133) | *b* | FB2 | *promotor-nar1:bW2bE1*, expression of active b heterodimer under control of the *nar1* promoter, strain grows filamentous upon nitrogen change (Brachmann et al., 2001) |
| AB33_rrm4Δ<br>(Uma273) | *rrm4* | AB33 | carrying a deletion of *rrm4* (Becht et al., 2005) |
| AB33_rrm4-egfp<br>(UMa274) | *rrm4* | AB33_rrm4Δ | expressing Rrm4 C-terminally fused to eGfp, endogenous promoter (Becht et al., 2005) |
| AB33_mR1-egfp<br>(UMa311) | *rrm4* | AB33_rrm4Δ | expressing a mutated version Rrm4 C-terminally fused to eGfp mutation in RRM1: TVEF (116-119 aa) to AAAA, endogenous promoter (Becht et al., 2006) |
| AB33_mR2-egfp<br>(UMa312) | *rrm4* | AB33_rrm4Δ | expressing a mutated version Rrm4 C-terminally fused to eGfp mutation in RRM2: VLEF (201-205 aa) to AAAA, endogenous promoter (Becht et al., 2006) |
| AB33_mR3-egfp<br>(UMa313) | *rrm4* | AB33_rrm4Δ | expressing a mutated version Rrm4 C-terminally fused to eGfp mutation in RRM3: FVSF (362-368 aa) to AAAA, endogenous promoter (Becht et al., 2006) |
| AB33_ egfp<br>(UMa486) | *IP locus* | AB33 | expressing eGFP under the constitutive promoter pOtef (Baumann et al., 2014) |
| AB33_upa1-egfp/mMLLE3-mKate2 (UL167) | *rrm4*<br>*upa1* | AB33_upa1-egfp | expressing Upa1 C-terminally fused to eGfp and Rrm4-M3-αi,iiΔ C-terminally fused to mKate2. Like Rrm4-kat but carrying the deletion of $1^{st}$and$2^{nd}$ α-helix of MLLE3 domain. Residues of Rrm4 from 678 to 704 were replaced with a HAtag-HRV3C protease recognition site (Devan et al., 2024) |
| AB33_ssd1 -gfp<br>(UMa2700) | *ssd1* | AB33 | expressing Ssd1 C-terminally fused to eGfp, endogenous promoter (**this study**, plasmid pUMa3918, performed by MKT) |
| AB33_pcrg_ssd1-gfp (UMa 2950) | *ssd1* | AB33 | expressing Ssd1 C-terminally fused to eGfp, inducible Pcrg1 promotor (**this study**, plasmid pUMa4349, perfomed by MKT) |
| AB33_ssd1-gfp/rrm4-mkate2<br>(UMa3049) | *ssd1*<br>*rrm4* | AB33_ssd1-gfp | expressing Ssd1 C-terminally fused to eGfp, endogenous promoter and Rrm4 C-terminally fused to mKate2, endogenous promoter (**this study**, plasmid pUMa2985, perfomed by MKT) |
| AB33_ssd1-gfp/rrm4Δ (UMa3125) | *ssd1* | AB33_ssd1-gfp | expressing Ssd1 C-terminally fused to eGfp, endogenous promoter and *rrm4* deltion background (**this study**, plasmid pUMa1750, performed by MKT) |
| AB33_ssd1-gfp/upa1Δ<br>(UMa2949) | *ssd1*<br>*upa1* | AB33_ssd1-gfp | expressing Ssd1 C-terminally fused to eGfp, endogenous promoeor and *upa1* deltion background (**this study**, plasmid pUMa1915, performed by MKT) |
| AB33_rab5a-gfp/rrm4Δ<br>(UMa2371) | *rrm4*<br>*rab5a* | AB33_rrm4Δ | expressing Rab5a N-terminally fused to eGfp and *rrm4* deltion background (**this study**, plasmid pUMa1712, performed by CH) |
| AB33_upa1-gfp/rrm4Δ<br>(UMa1048) | *rrm4*<br>*upa1* | AB33_rrm4Δ | expressing Upa1 C-terminally fused to eGfp and *rrm4* deletion background (Pohlmann et al., 2015) |

| | | | |
|---|---|---|---|
| AB33_rab5a-gfp/upa1Δ<br>(UMa1344) | *rab5a*<br>*upa1* | AB33_upa1Δ | expressing Rab5a N-terminally fused to eGfp and *upa1* deletion background (Pohlmann et al., 2015) |
| AB33_ssd1-gfp/mR1-mKate2<br>(UMa3219) | *ssd1*<br>*rrm4* | AB33_ssd1-gfp | expressing Ssd1 C-terminally fused to eGfp, endogenous promoter, and a mutated version Rrm4 C-terminally fused to mKate2 mutation in RRM1: TVEF (116-119 aa) to AAAA, endogenous promoter (**this study**, pUMa4569, performed by CH) |
| AB33_Pgsc1:3xeGfp-Gsc1_3'UTR<br>(UL491) | *gsc1* | AB33 | expressing Gsc1 N-terminally fused to triple eGfp in the native locus (this study, plasmid pUL775, performed by JP) |
| AB33 Pcrg:ssd1-mKate2_Tnos (upp3,HygR) /Pgsc1:3xeGfp-Gsc1_3'UTR (Gsc1, G418)<br>(UL492) | *gsc1*<br>*upp3* | AB33_Gsc1-G3 | expressing Gsc1 N-terminally fused to triple eGfp in the native locus and expressing Ssd1 C-terminally fused to mKate2 under inducible Pcrg1 promoter (this study pUMa4624, performed by JP) |
| AB33 Pcrg:ssd1-mKate2_Tnos (upp3,HygR) /Pgsc1:3xeGfp-Gsc1_3'UTR (Gsc1, G418) / ssd1D (ssd1, NatR)<br>(UL510) | *gsc1*<br>*upp3*<br>*ssd1* | UL492 | expressing Gsc1 N-terminally fused to triple eGfp in the native locus and expressing Ssd1 C-terminally fused to mKate2 under the inducible Pcrg1 promoter and *ssd1* deletion (this study pUMa4170, performed by JP) |

### Appendix Table S2: Description of plasmids generated for *U. maydis* strain generation

| Plasmid | Plasmid ID | Resistance cassette | Short description |
| --- | --- | --- | --- |
| ssd1-gfp_Tnos_hygR | pUMa3918 | hygR | Integrative plasmid for the generation of an ssd1-gfp fusion gene at the native *ssd1* locus of *U. maydis*. In this construct, the stop codon of ssd1 is replaced by a gfp gene. Transcription is terminated by the nos terminator. Hygromycin resistance cassette is used as the selection marker (this study, MKT). |
| natR_Pcrg1_ssd1 | pUMa4349 | natR | Integrative plasmid for the generation of a native ssd1 gene under arabinose-inducible control at the native ssd1 locus of *U. maydis*. In this construct, the native ssd1 promoter (approximately 1000 nucleotides upstream of the start codon) is removed and replaced by a nourseothricin resistance cassette followed by the arabinose-inducible $P_{crg1}$ promoter (this study, MKT). |
| rrm4Δ_rrm4-mKate2_Tnos_natR | pUMa2985 | natR | Integrative plasmid for replacing the native *rrm4* gene in *U. maydis* with an rrm4-mKate2 fusion gene, followed by the nos terminator and a nourseothricin resistance cassette. |
| rrm4Δ_natR | pUMa1750 | natR | Integrative plasmid for knockout of the rrm4 gene in *U. maydis*. The *rrm4* gene is replaced by a nourseothricin resistance cassette (Becht et al., 2005). |
| upa1Δ_genR | pUMa1915 | genR | Integrative plasmid for knockout of the *upa1* gene *in U. maydis*. The *upa1* gene is replaced by a geneticin resistance cassette (Pohlmann et al., 2015). |
| mR1-mKate2_Tnos_ genitR | pUMa4569 | genitR | Integrative plasmid for generating a mutant version of rrm4 C-terminal fused with mKate2-HA. Mutation in RRM1: TVEF (116-119 aa) to AAA, construct under control of the endogenous promoter of rrm4. (Stoffel et al., 2025). |
| Ptef_Rab5a-Gfp_cbxR | pUMa1712 | cbxR | Plasmid for ectopic integration and expression of rab5a-Gfp. Contains the 911 bp ORF of rab5a N-terminally fused with eGfp flanked upstream and downstream by the constitutively active promoter Ptef and the transcriptional terminator Tnos upstream and downstream, respectively (Pohlmann et al., 2015). |
| Pcrg_ssd1-mKate2_hygR | pUMa4624 | hygR | Plasmid for ectopic integration and expression of ssd1-mKate2. For integration into the upp3 locus. Hygromycin resistance cassette is used as the selection marker (this study, KM). |
| ssd1Δ_natR | pUMa4170 | natR | Integrative plasmid for knockout of the *ssd1* gene *in U. maydis*. The *ssd1* gene is replaced by a nourseothricin resistance cassette (this study, MKT). |
| gsc1-g3_ genitR | pUL775 | genitR | Integrative plasmid for the generation of an gsc1-3xgfp fusion gene at the native *gsc1* locus of *U. maydis.* N-terminal interaction of three eGfp and geneticin resistance cassette for selection (this study, JP). |

### Appendix Table S3:Description of *S. cerevisiae* plasmid combinations used for Y3H assays

| Strain designation | Host strain | RNA Bait Plasmid (*URA3*, *ADE2*) | Protein Prey Plasmid (*LEU2*) | Short description |
| --- | --- | --- | --- | --- |
| Y3H gsc1 control | L40 coat | pIIIA/MS2-[CGTTCCTT]$_3$ | pACTII (empty) | Negative control for *gsc1* RNA bait |
| Y3H gsc1 *Sc*Ssd1-G | L40 coat | pIIIA/MS2-[CGTTCCTT]$_3$ | *Sc*Ssd1-862-Gfp-pACTII | Testing interaction of *Sc* Ssd1 with *gsc1* motif |
| Y3H gsc1 *Um*Ssd-G | L40 coat | pIIIA/MS2-[CGTTCCTT]$_3$ | *Um*Ssd1-1021-Gfp-pACTII | Testing interaction of *Um* Ssd1 with *gsc1* motif |
| Y3H gsc1 Khd4-G | L40 coat | pIIIA/MS2-[CGTTCCTT]$_3$ | Khd4-1281-Gfp-pACTIIAde | Specificity control: Khd4 against *gsc1* motif |
| Y3H Khd4-bs control | L40 coat | pIIIA/MS2-[AUACCC]$_6$ | pACTII (empty) | Negative control for Khd4 RNA bait |
| Y3H Khd4-bs *Sc*Ssd-G | L40 coat | pIIIA/MS2-[AUACCC]$_6$ | *Sc*Ssd1-862-Gfp-pACTII | Specificity control: *Sc* Ssd1 against Khd4 motif |
| Y3H Khd4-bs *Um*Ssd1-G | L40 coat | pIIIA/MS2-[AUACCC]$_6$ | *Um*Ssd1-1021-Gfp-pACTII | Specificity control: *Um* Ssd1 against Khd4 motif |
| Y3H Khd4-bs Khd4-G | L40 coat | pIIIA/MS2-[AUACCC]$_6$ | Khd4-1281-Gfp-pACTIIAde | Positive control for Khd4 and its cognate motif |

### Appendix Table S4: Description of plasmids used for *S. cerevisiae* Y3H assays

| Plasmid | Marker | Short description |
|---|---|---|
| pIIIA/MS2-1 / pIIIA/MS2-2 | *URA3*, *ADE2* | Plasmid for expression of hybrid RNA baits. Similar to pIII/MS2-1 and pIII/MS2-2 but carries the *ADE2* gene in addition to *URA3*. |
| pACTII | *LEU2* | Multicopy plasmid (constructed by Steve Elledge’s laboratory) used to create a hybrid protein linked to the GAL4 Activation Domain. Contains an HA epitope tag for immunodetection and a polylinker for cloning, expressed from the ADH promoter. |
| pIIIA/MS2-$[CGTTCCTT]_3$ | *URA3*, *ADE2* | RNA bait plasmid expressing the LexA-MS2 coat protein (MS2-CP) fusion and three hexameric repeats of the *gsc1* 5′-UTR target motif (CNYUCNYU). |
| pIIIA/MS2-$[AUACCC]_6$ | *URA3*, *ADE2* | RNA bait plasmid expressing the LexA-MS2 coat protein (MS2-CP) fusion and six hexameric repeats of the Khd4-specific control motif. |
| ScSsd1-862-Gfp-pACTII | *LEU2* | Prey plasmid expressing *S. cerevisiae* Ssd1 (amino acids 1–862) fused to Gfp and the GAL4 Activation Domain. |
| UmSsd1-1021-Gfp-pACTII | *LEU2* | Prey plasmid expressing *U. maydis* Ssd1 (amino acids 1–1021) fused to Gfp and the GAL4 Activation Domain. |
| Khd4-1281-Gfp-pACTIIAde | *LEU2*, *ADE2* | Prey plasmid expressing the *U. maydis* control protein Khd4 fused to Gfp and the GAL4 Activation Domain. |
